# Quantitative adverse outcome pathway modeling using heterogeneous data: Development and evaluation of models for androgen disruption leading to reduced anogenital distance

**DOI:** 10.64898/2026.12.17.774793

**Authors:** You Song, Henrieta Hlisníková, Deepika Deepika, Anna Itkonen, Johanna Zilliacus, Marta Axelstad, Marie Louise Holmer, Terje Svingen, S. Jannicke Moe, Vikas Kumar, Anna Beronius

## Abstract

Quantitative adverse outcome pathways (qAOPs) can help predict the magnitude of adverse effects from measurements of earlier biological events. Using androgen disruption leading to shorter anogenital distance (AGD) in male offspring as a case study, we examined whether existing heterogeneous data could support qAOP development and prediction across chemicals. Published studies, public databases, and unpublished experiments provided data on androgen receptor (AR) antagonism, testosterone synthesis, and AGD. Mixed-effects modeling helped assess which data could be combined, and toxicokinetic estimates facilitated comparisons between *in vitro* and *in vivo* exposures. We used four chemicals for model development and reserved three for evaluation. Of 710 records, 561 met the inclusion criteria. After dose adjustment, differences between chemicals accounted for most variation in AGD. We fitted empirical models for five of six key event relationships (KERs). Only the AR-AGD model had sufficient paired data for separate evaluation. Fitted to flutamide alone, this model predicted the body weight-adjusted AGD index for 48 dose groups. Root-mean-square error was 38% lower than when predicting no change from control. Vinclozolin accounted for 45 groups and drove the improvement, although the model underestimated the largest reductions in AGD. Predictions showed no clear improvement for fenitrothion. The predictive performance of the AR-AGD model varied between chemicals, and its wider applicability remains uncertain. The approach developed in this study provides a systematic means of using existing heterogeneous data to quantify KERs, assess their predictive value across chemicals, and identify additional measurements needed to advance qAOP development for chemical safety assessment.

## 1. INTRODUCTION

The adverse outcome pathway (AOP) framework provides a mechanistic basis for understanding how chemical interactions with biological targets can lead to adverse effects of regulatory concern. An AOP connects a molecular initiating event (MIE) to an adverse outcome (AO) through a series of causally linked key events (KEs) at different levels of biological organization (Ankley et al., 2010). Key event relationships (KERs) describe how one event leads to the next, and AOPs that share KEs can be integrated into an AOP network (Knapen et al., 2018).

As international efforts to reduce and ultimately replace animal testing continue, AOPs play an increasingly important role in supporting the use of new approach methodologies (NAMs) in regulatory decision-making (OECD, 2017). This is particularly relevant to endocrine disruption (ED) assessment, where NAMs are increasingly used to characterize the endocrine activity of chemicals (Holmer et al., 2025). In the European Union (EU), scientific criteria for identifying endocrine disruptors have been established under the Biocidal Products Regulation (EC, 2017) and the Plant Protection Products Regulation (EC, 2018). More recently, specific hazard classes for ED were introduced under the Classification, Labelling and Packaging (CLP) Regulation (EC, 2023). All three regulatory frameworks require evidence of an adverse effect, endocrine activity, and a biologically plausible link between the two. AOPs provide a mechanistic basis for evaluating such links.

For certain regulatory applications, it is also important to determine how much perturbation of an upstream KE is needed to produce an adverse effect. A quantitative AOP (qAOP) addresses this question by quantifying the relationships between KEs, allowing the magnitude of an AO to be estimated from measurements of earlier events (Conolly et al., 2017; Perkins et al., 2019). Individual quantitative KERs (qKERs) can be developed by fitting empirical response-response models to paired measurements of upstream and downstream KEs (Doering et al., 2019; Paini et al., 2022). Where the two KEs have been measured at different exposure levels, their responses can be estimated from fitted dose-response curves at comparable exposures (Zgheib et al., 2019; Jarzina et al., 2022). More complex AOP networks can be modeled using approaches such as piecewise structural equation modeling (PSEM) and Bayesian networks (BNs) (Cao et al., 2023).

A well-established example of qAOP modeling links aromatase inhibition in fathead minnows to impaired egg production and subsequent changes in population size (Conolly et al., 2017). Other applications include thyroid hormone disruption leading to abnormal brain development in rats (Hassan et al., 2017), quantitative modeling of KEs associated with oxidative stress-induced renal toxicity (Zgheib et al., 2019), and the development of a qAOP network for ultraviolet B radiation in *Daphnia magna* (Song et al., 2020). Several studies have also examined how well qAOP models predict reproductive effects across fish species and chemicals (Doering et al., 2019; Yao et al., 2025; Liu et al., 2026).

Despite these advances, the development of qAOPs remains limited by the availability and comparability of experimental data (Perkins et al., 2019; Spinu et al., 2020). Ideally, multiple KEs would be measured in the same experiment across a sufficiently wide range of exposures. In practice, existing data often come from studies that differ in species, experimental systems, exposure conditions, and measures of response (Paini et al., 2022). Combining these data requires careful consideration of biological differences and the extent to which responses can be harmonized (Doering et al., 2019). Relating *in vitro* responses to *in vivo* outcomes often requires toxicokinetic (TK) modeling to estimate internal concentrations resulting from administered doses and facilitate comparisons with concentrations tested *in vitro* (Wetmore et al., 2012; OECD, 2021). The timing of KE measurements can further influence the quantitative relationships and their predictive performance (Hultman et al., 2026). A central question is whether qKERs derived from such heterogeneous data can reliably predict responses to chemicals beyond those used for model development.

The AOP network for androgen disruption leading to shorter anogenital distance (AGD) in male mammalian offspring provides a useful case for examining this question. AGD is a sensitive biomarker of androgen action during fetal development (Schwartz et al., 2019; Svingen, 2026). A shortened AGD in male offspring indicates impaired masculinization and is considered an adverse outcome in regulatory toxicology (Svingen et al., 2025). Two AOPs in this network lead to shorter AGD through androgen receptor (AR) antagonism (AOP 306) and reduced testosterone synthesis (AOP 307), respectively (Svingen et al., 2025). Several upstream events can be measured *in vitro*, while AGD provides a continuous measure of the AO *in vivo*.

Previous studies have established a substantial body of evidence linking reduced AR activity to shorter AGD (Holmer et al., 2024). However, Gray et al. (2020) found only a weak association between *in vitro* AR antagonist potency and the dose required to reduce AGD in male rats. Using quantitative *in vitro* to *in vivo* extrapolation (QIVIVE), Scholze et al. (2020) predicted that several pesticides would shorten AGD in male rats and confirmed this effect experimentally for three of them. Quantitative models based on fetal testicular testosterone production have also been used to predict adverse effects on male reproductive development across individual phthalates and their mixtures (Gray, 2023; Gray et al., 2024). An important question that remains is whether comparable changes in an upstream KE produce comparable reductions in AGD across a wider range of chemicals.

Using this AOP network as a case study, we examined the extent to which existing heterogeneous data can support qAOP development and prediction across chemicals. The specific objectives were to (i) determine which data from different sources could be harmonized and combined for modeling, (ii) develop empirical qKER models and evaluate their predictive performance and transferability using experimental observations for chemicals excluded from model development, and (iii) identify the main limitations of the models and the additional measurements needed to improve their predictive performance.

## 2. MATERIALS AND METHODS

### 2.1 Selection of key events and relationships for quantitative modeling

The AOP network described by Svingen et al. (2025) provided the basis for selecting KEs and KERs for quantitative modeling. In AOP 306, AR antagonism (Event 26) is the MIE. In AOP 307, no MIE has been established, and the earliest confirmed KE is decreased intratesticular testosterone (Event 2298), followed by decreased circulating testosterone (Event 1690) (AOP-Wiki, 2025). To incorporate *in vitro* measurements of testosterone production, we extended AOP 307 by including decreased cellular testosterone (Event 2468) upstream of Event 2298. AOP-Wiki Event IDs were used to identify measurements of the same biological event across studies using different terminology (Knapen et al., 2018).

Six KERs were selected for analysis. Four linked individual upstream events to decreased AGD (Event 1688), and two described the links between cellular, intratesticular, and circulating testosterone. We excluded decreased AR activation (Event 1614) and altered AR-mediated gene transcription (Event 286) because neither KE had sufficient quantitative data for modeling. As a result, several KERs span intermediate events in the original AOP network. Figure 1 summarizes the overall study workflow.

**Figure 1.**
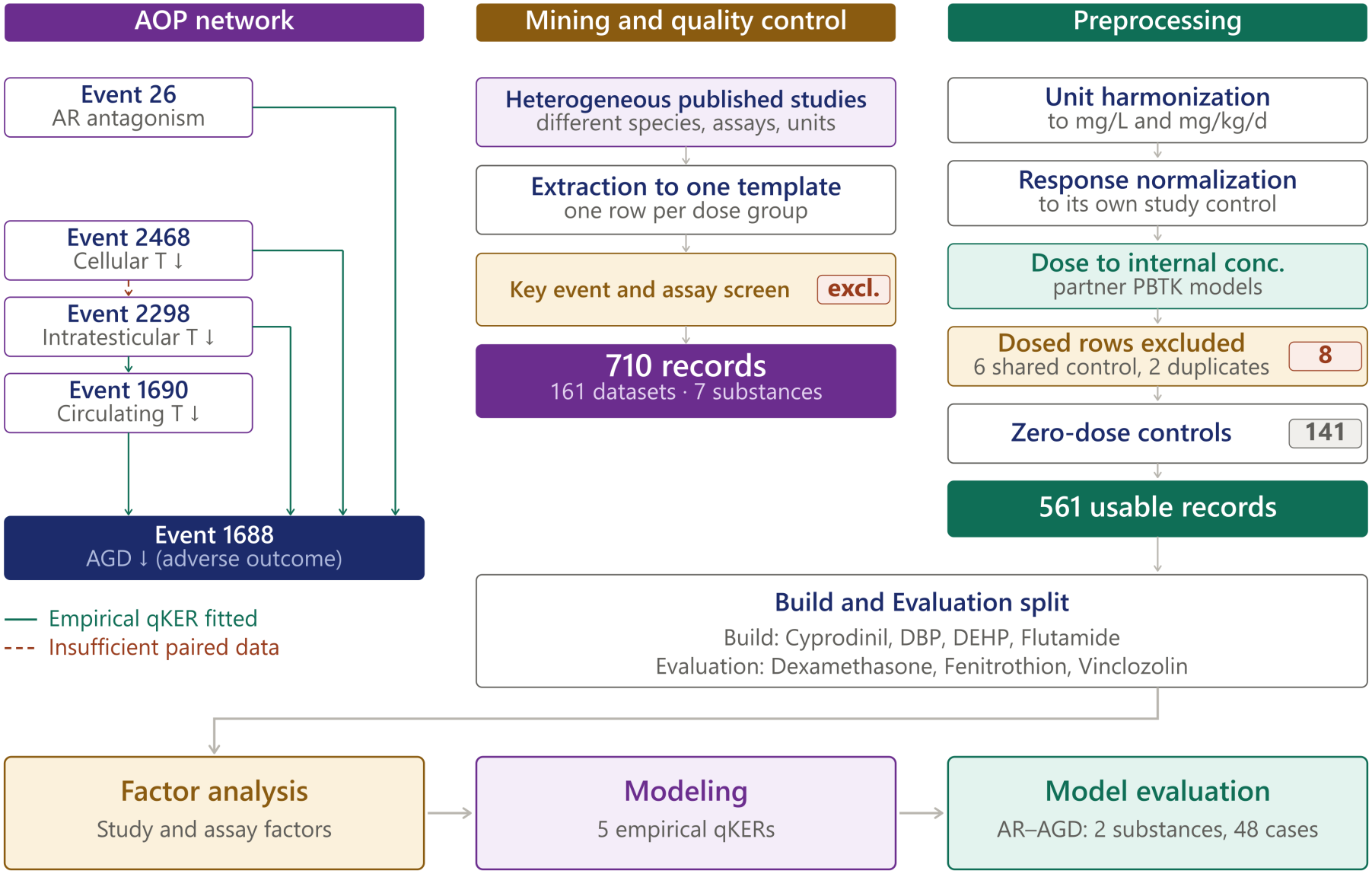
Study workflow from data mining and quality control through model fitting and evaluation.

### 2.2 Data mining and relevance screening

We selected seven substances for which the available evidence implicated only one of the two AOPs. For each substance, measurements of AGD and at least one upstream KE were available, with sufficient data across studies to consider dose-response modeling. Individual studies could therefore contribute measurements of a single KE or observations at a single exposure level and a control.

Supporting documents from the European Chemicals Agency (ECHA) were used to identify original studies on dibutyl phthalate (DBP) and bis(2-ethylhexyl) phthalate (DEHP). For the other five substances, we searched PubMed for English-language articles using the names of the substances and KEs (Table S1). After screening titles and abstracts for relevance to the AOP network, we extracted dose-response data from the original articles. Only results that could be assigned to a selected KE were included.

The Tox21 AR antagonist assays provided measurements of AR activity for Event 26 (Kleinstreuer et al., 2017). Scholze et al. (2020) reported testosterone production in human H295R cells exposed to cyprodinil (Event 2468). Two studies provided previously unpublished data. One measured circulating testosterone and AGD in rats exposed prenatally to DEHP. The other measured testosterone production in human H295R cells exposed to dexamethasone. The compiled data contained 85 distinct source labels, including Tox21 assay identifiers.

To evaluate whether the qKERs could predict responses to other chemicals, we divided the seven substances into two sets before model fitting. Only the Build set, comprising cyprodinil, DBP, DEHP, and flutamide, was used for qKER fitting and selection. Dexamethasone, fenitrothion, and vinclozolin formed the Evaluation set. Table S1 lists the KERs that each substance could inform.

### 2.3 Data preprocessing

A record represented a single dose or concentration group. Two linked worksheets connected each measurement to the study conditions, the original source, any adjustments, and the reason for including or excluding the record. A dataset comprised measurements of one event for one substance under the same conditions. An experiment that measured AGD at several ages, for example, contributed a separate dataset for each age. To facilitate comparisons across studies, we expressed concentrations in mg/L, administered doses in mg/kg body weight/day, and responses relative to the study control. The anogenital index accounts for body size by dividing AGD by the cube root of body weight (Supplementary Methods S1 and S2).

Three adjustments brought 130 of the 710 source records onto comparable scales before selection. For studies that standardized male AGD indices using both male and female control values, we expressed the indices relative to the male control using a reference ratio derived from Scholze et al. (2020). We also examined how uncertainty in the fetal weights used to calculate the index affected the model (Supplementary Methods S2). We divided nominal flutamide concentrations (mg/L) by 20.7 to account for the greater potency of hydroxyflutamide. For studies that used a dosed group as the reference, we recalculated responses relative to the zero-dose control. The original values and correction factors were retained. For each *in vivo* study, we also recorded the extent to which the exposure period overlapped with the masculinization programming window (MPW) for the species (Welsh et al., 2008; Supplementary Methods S2).

### 2.4 PBTK modeling and quantitative in vitro to in vivo extrapolation

To relate doses administered in animal studies to concentrations tested *in vitro*, we used physiologically based toxicokinetic (PBTK) models of pregnancy to estimate the peak total concentration in maternal plasma (Cmax) at each administered dose. We chose Cmax because the *in vitro* exposures were generally brief. To keep each dose-response curve on a single exposure scale, we used maternal Cmax only when estimates were available for every dosed group for a substance. Three DBP records came from a xenograft study to which the pregnancy model did not apply. We therefore retained administered dose for all DBP records. Quantitative *in vitro* to *in vivo* extrapolation (QIVIVE) assumed that total maternal Cmax was comparable to nominal assay concentrations without correction for protein binding. For flutamide, we assumed that the potency-adjusted value was comparable to the Cmax of the parent compound. The output table did not specify the simulated route or schedule. We used the same conversion for oral gavage and subcutaneous injection and examined how the exposure assumptions affected AR-AGD predictions (Supplementary Methods S2 and S3).

### 2.5 Mixed-effects modeling

Before pooling the AGD data, we examined how much variation remained after accounting for dose. A mixed-effects model estimated the variation between substances, between studies of the same substance, and within studies. The model included a B-spline in log10 administered dose and random effects for substance and study nested within substance. This approach allowed us to retain seven records from three substances with too few exposure levels to fit separate four-parameter AGD curves. The spline allowed the shape of the dose response to vary while keeping the model linear in its parameters. This made it possible to perform likelihood-ratio tests and estimate intervals for variance ratios. Potency estimates were obtained from a separate log-logistic model (Section 2.6).

We tested exposure window, age at measurement, species, administration route, and AGD basis separately. Because all records belonged to the same source category, we could not test the effect of this factor. The timing analysis used gestation days (GD) 15.5 to 18.5 for both species, with a separate check using species-specific windows. To assess how data selection and harmonization affected the results, we conducted two sensitivity analyses. The primary analysis and the first sensitivity analysis, which applied broader inclusion criteria, both included the same 144 harmonized AGD records. The second sensitivity analysis used the original normalized responses. To examine how the choice of AGD measure affected the results, we also replaced the 94 calculated indices with relative distances while retaining the 50 published indices (Supplementary Methods S4).

Two bootstrap analyses provided intervals for the proportion of variation at each level. The first simulated observations from the fitted model. The second resampled whole substances to assess how much the estimates depended on the seven substances available. Within each substance, we shuffled MPW coverage labels across dosing schedules and species, route, and AGD basis labels across studies (Supplementary Methods S4).

### 2.6 Dose-response modeling

For each combination of substance and event with at least four distinct positive exposure levels, we fitted a four-parameter log-logistic curve using bounded nonlinear least squares. The fitted response at exposure *x* was *y* = bottom + (top − bottom) / (1 + (*x* / EC50)^hill). At the EC50, the fitted response lies halfway between the upper and lower limits of the curve. A benchmark exposure, by contrast, corresponds to a specified change from the study control. A benchmark was reported only if the curve reached that response within the tested range. To assess curve shape, we plotted the fitted log-logistic curves alongside the observed responses. Because a four-parameter fit can yield a high R² with only six or seven data points, we reported R² alongside the number of observations. We flagged fits if the EC50 lay outside the tested range, if R² was below 0.10 (degenerate) or between 0.10 and 0.30 (weak), or if there were fewer than three observations per parameter. We also flagged curves that showed a step-like change between adjacent exposure levels when the Hill slope reached its preset limit.

Each record carried equal weight in the primary analysis. To assess how much the estimates depended on the precision of the group means, we repeated the fits with weights proportional to the inverse variance of each normalized mean. Missing standard errors were estimated from records for the same event (Supplementary Methods S5). Two additional sensitivity analyses separately excluded 89 high-throughput measurements reported as percent changes and seven DBP records with blank control entries in the transcription. Initial screening excluded dose groups flagged for overt general toxicity that could confound interpretation of the response.

### 2.7 Empirical qKER development and evaluation

For each measured downstream response, we sought an upstream measurement for the same substance at the same exposure. Matching *in vitro* and *in vivo* measurements required the conversion described in Section 2.4. Where several upstream measurements matched, we used their mean. When no direct match was available, we interpolated along the upstream curve within its tested range. For Build pairs only, the fitted plateau was also used to estimate responses below the tested range if the fitted response at the lowest tested exposure differed from the plateau by less than 0.05 (Supplementary Methods S6). No study identified individual animals in which both responses had been measured. Borch et al. (2006) measured intratesticular and circulating testosterone in the same four DEHP dose groups, allowing pairing at the group level.

Using the harmonized Build pairs, we fitted the downstream response (*d*) as a function of the upstream response (*u*). Only converged fits away from parameter bounds were eligible. For circulating testosterone to AGD, we required no shortening through this KER at or above control, leaving the power and threshold-linear equations. We minimized prediction error across omitted datasets or, if cross-validation was infeasible, the residual sum of squares in Build. We fixed the equation, coefficients, and input range before evaluation (Supplementary Methods S6).

For each held-out substance with a usable AR curve, we estimated AR activity at the exposure corresponding to each measured AGD group mean. A prediction was included in the evaluation only if the exposure fell within the tested assay range and the estimated AR activity fell within the fitted qKER range. We compared the model’s root-mean-square error (RMSE) with the error obtained by assuming no change from control. A separate retrospective comparison used the pooled mean of all observed AGD indices in the evaluation. To estimate uncertainty, we resampled whole datasets and, separately, whole experiments, keeping the curves and qKER fixed (Supplementary Methods S6).

One experiment used a common vehicle control for flutamide and vinclozolin (Hass et al., 2007, Table 1, Study 1). To prevent the same control from contributing to both model fitting and evaluation, we retained the flutamide groups in Build and excluded the six exposed vinclozolin groups from all primary analyses. These six groups were reinstated in a sensitivity analysis (Supplementary Information).

**Table 1.**
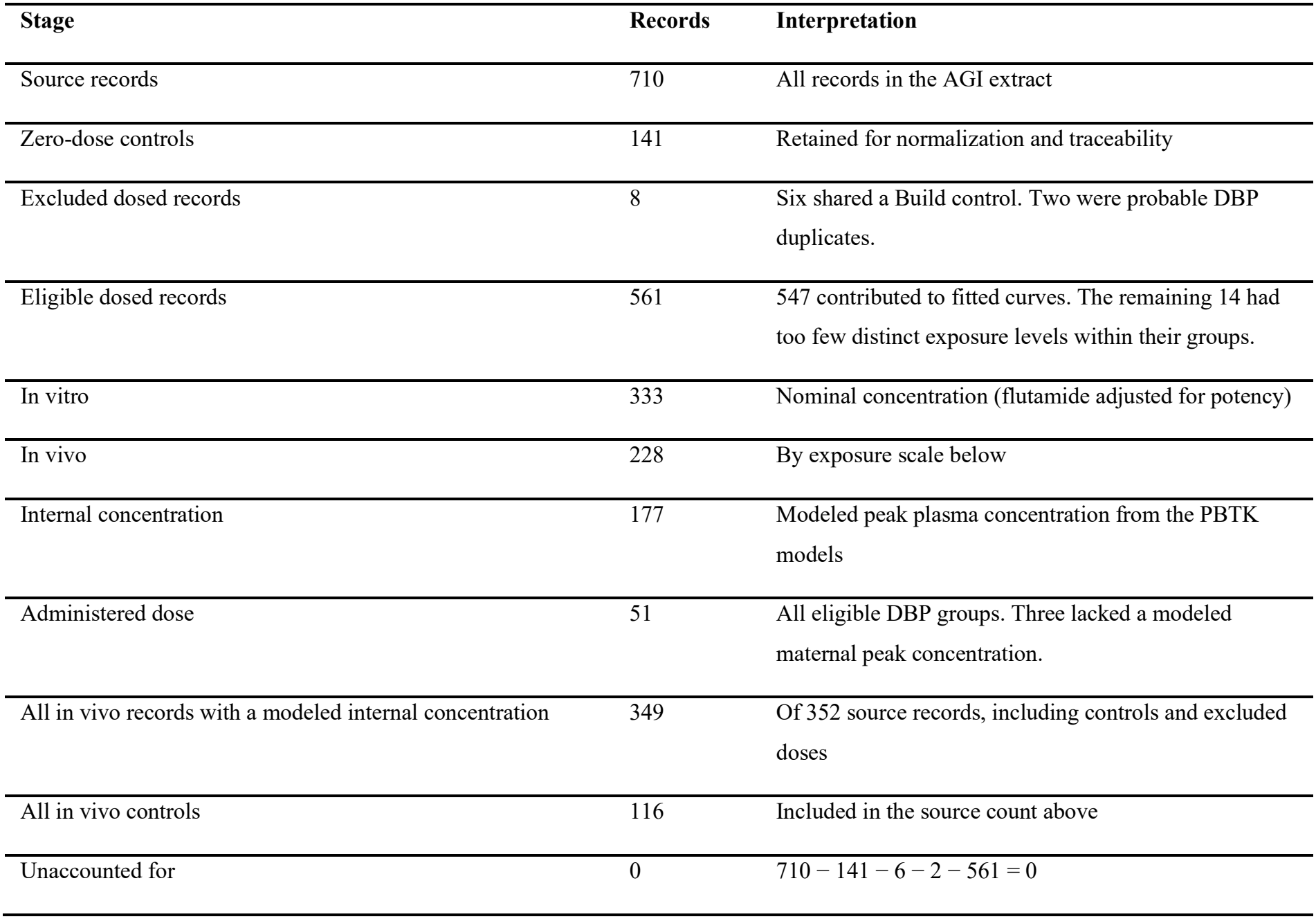
Record counts from data extraction to selection for modeling.

| **Stage** | **Records** | **Interpretation** |
|---|---|---|
| Source records | 710 | All records in the AGI extract |
| Zero-dose controls | 141 | Retained for normalization and traceability |
| Excluded dosed records | 8 | Six shared a Build control. Two were probable DBP duplicates. |
| Eligible dosed records | 561 | 547 contributed to fitted curves. The remaining 14 had too few distinct exposure levels within their groups. |
| In vitro | 333 | Nominal concentration (flutamide adjusted for potency) |
| In vivo | 228 | By exposure scale below |
| Internal concentration | 177 | Modeled peak plasma concentration from the PBTK models |
| Administered dose | 51 | All eligible DBP groups. Three lacked a modeled maternal peak concentration. |
| All in vivo records with a modeled internal concentration | 349 | Of 352 source records, including controls and excluded doses |
| All in vivo controls | 116 | Included in the source count above |
| Unaccounted for | 0 | 710 − 141 − 6 − 2 − 561 = 0 |

### 2.8 Software and reproducibility

We used Python 3.12 with pandas, NumPy, SciPy, statsmodels, Matplotlib, and openpyxl. The scripts verified that the Build and Evaluation sets shared no substances or records. We used fixed random seeds for resampling and simulation. Separate scripts reproduce the sensitivity analyses.

## 3. RESULTS

### 3.1 Data coverage across the AOP network

The 710 source records covered seven substances, five events in the AOP network, and 161 datasets. Following relevance screening, 561 dosed records from 158 datasets were retained for analysis. Figure 2 shows the selected events, their connections, and the available data. AR antagonism accounted for the largest number of records (308 from 38 datasets), whereas AGD was measured in the largest number of datasets (144 records from 63 datasets). Data on cellular and circulating testosterone were more limited, comprising 25 records from nine datasets and 20 records from 15 datasets, respectively.

**Figure 2.**
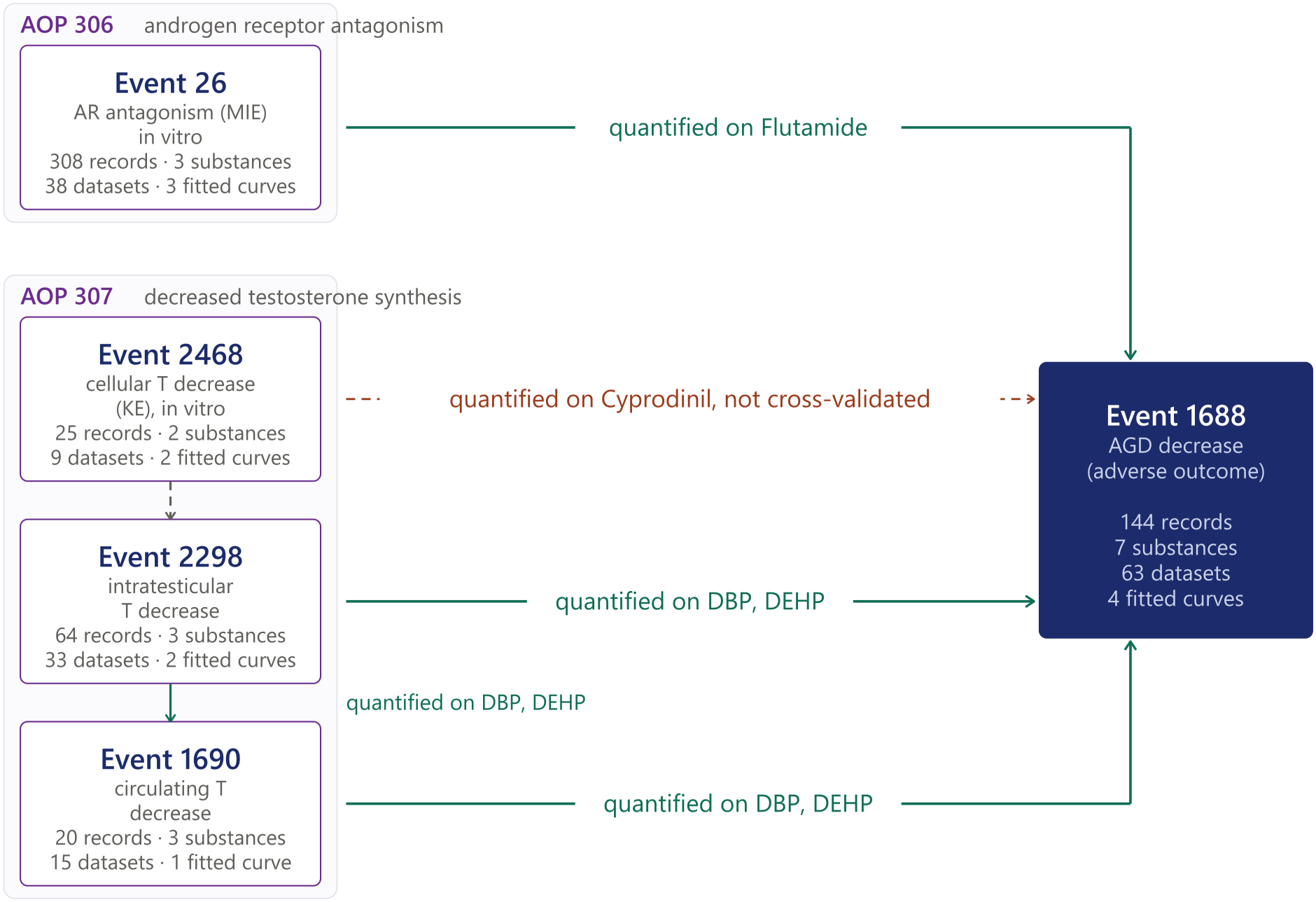
Data coverage and fitted KERs in the AOP network.

### 3.2 Data selection for modeling

The 141 controls served as the reference for normalization. Six exposed vinclozolin groups shared a control with flutamide in the Build set and were therefore excluded from the primary analyses (Table 1). We also excluded two probable duplicate DBP records (Supplementary Methods S1). Of the 561 eligible records, 547 contributed to the 12 fitted dose-response curves. The remaining 14 records covered six combinations of substance and event, each with fewer than the four distinct positive exposure levels required for curve fitting.

### 3.3 Dose translation

Nominal concentrations in the *in vitro* assays (mg/L) are shown before potency adjustment (Figure 3). PBTK models estimated maternal Cmax at every dose (mg/kg body weight/day) for six substances, five of which also had *in vitro* data.

**Figure 3.**
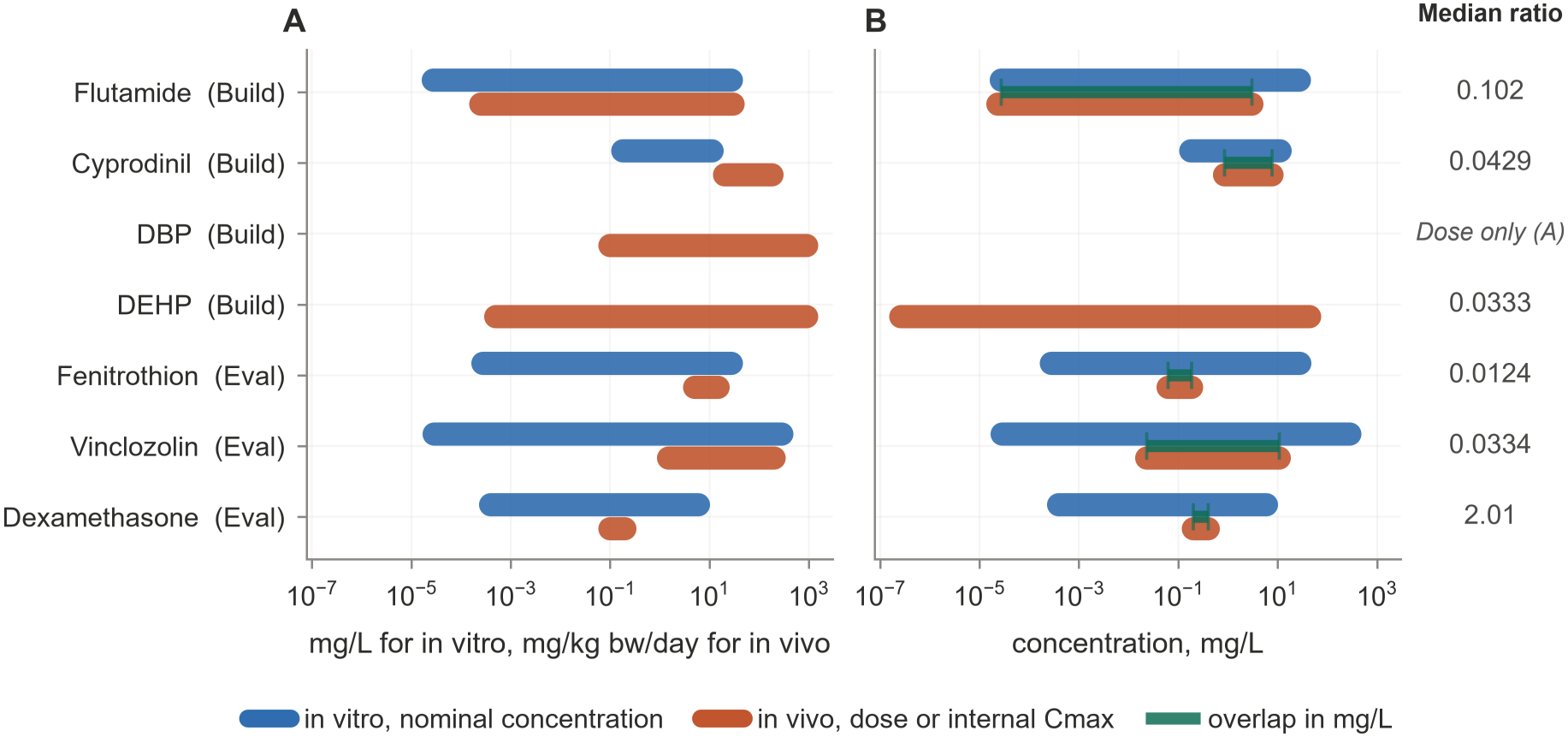
*In vitro* and *in vivo* exposure ranges before (A) and after (B) toxicokinetic conversion.

After conversion, the estimated maternal concentrations for cyprodinil fell within the range tested *in vitro*. The *in vitro* and *in vivo* concentration ranges also overlapped for vinclozolin. Across the six substances, the median ratio of modeled maternal Cmax to administered dose varied 162-fold, from 0.0124 mg/L per mg/kg body weight/day for fenitrothion to 2.01 for dexamethasone (Figure 3B). With concentrations and doses expressed in these units, the median ratio was below 1 for five substances and above 1 for dexamethasone. DBP remained on the administered-dose scale because three dosed records lacked modeled concentrations. The extent to which *in vitro* and *in vivo* measurements could be paired therefore varied among substances. For flutamide, pairing relied on the assumption that the potency-adjusted assay concentration was comparable to total maternal plasma Cmax (Section 4.3).

### 3.4 Data comparability across studies

Of the 144 eligible AGD records, 50 included a published anogenital index. For the remaining 94, we calculated the index from the reported AGD and body weight. When mean body weight was unavailable, a published index remained eligible, but raw AGD measurements could not be converted to indices and were therefore excluded before the source table was compiled. Fitted dose-response curves differed between studies that reported the index and those that provided the measurements needed to calculate it. Table S10 shows how the choice of records affected the EC50 estimates.

The AR measurements for Event 26 came from 13 *in vitro* assay systems. Yeast reporter assays had been excluded from pooled fits before the analysis table was compiled. Based on three consistency checks, we converted Tox21 responses from percentage changes relative to the positive control to the common response scale. The timing of exposure also influenced the amount of data available for modeling. For 29 Build observations, dosing ended half a day before the end of the species-specific MPW. Excluding these observations would have removed 25 measurements of intratesticular testosterone, so we retained them. The supplementary results describe the checks on assay comparability and exposure timing.

### 3.5 Mixed-effects modeling

After adjustment for administered dose, differences between substances accounted for 58.1% of the remaining variation in AGD, followed by differences within studies (24.0%) and between studies of the same substance (17.8%). Differences between substances accounted for the largest share of variation across all three analyses (55% to 58%) and across all tested degrees of freedom for the spline. However, the small number of substances limited the precision of this estimate. Resampling the seven substances gave a 95% bootstrap interval of 0.05% to 85.7%.

Age at measurement showed a possible association with the AGD index (likelihood-ratio test, p = 0.059). The largest estimated difference between age groups was 14% of the control value, but the evidence was inconclusive. Table S8 summarizes the results for all factors. For the exposure window, the likelihood-ratio test gave p = 0.133 and the permutation test gave p = 0.397. When the rat MPW was applied to both species, the estimated coefficient for coverage of this window was −0.043 (95% confidence interval −0.100 to +0.014). The likelihood-ratio test gave p = 0.219 for the original normalized responses and p = 0.264 when we replaced the 94 calculated indices with relative distances. These results do not establish that different exposure windows or response scales are interchangeable. Pooling across species and ages at measurement was considered provisional, whereas the available evidence was insufficient to support pooling across exposure windows or administration routes. Control-normalized AGD and the control-normalized anogenital index were kept separate (Table S9).

### 3.6 Dose-response modeling

Of the 12 dose-response curves, 10 had acceptable fits and two had weak fits (Figure 4). The two weak fits were for AGD following exposure to DBP (R² = 0.19) and cellular testosterone following exposure to dexamethasone (R² = 0.12). For both DBP and DEHP, the estimated EC50 for AGD exceeded the highest tested exposure and therefore relied on extrapolation (Table S5).

**Figure 4.**
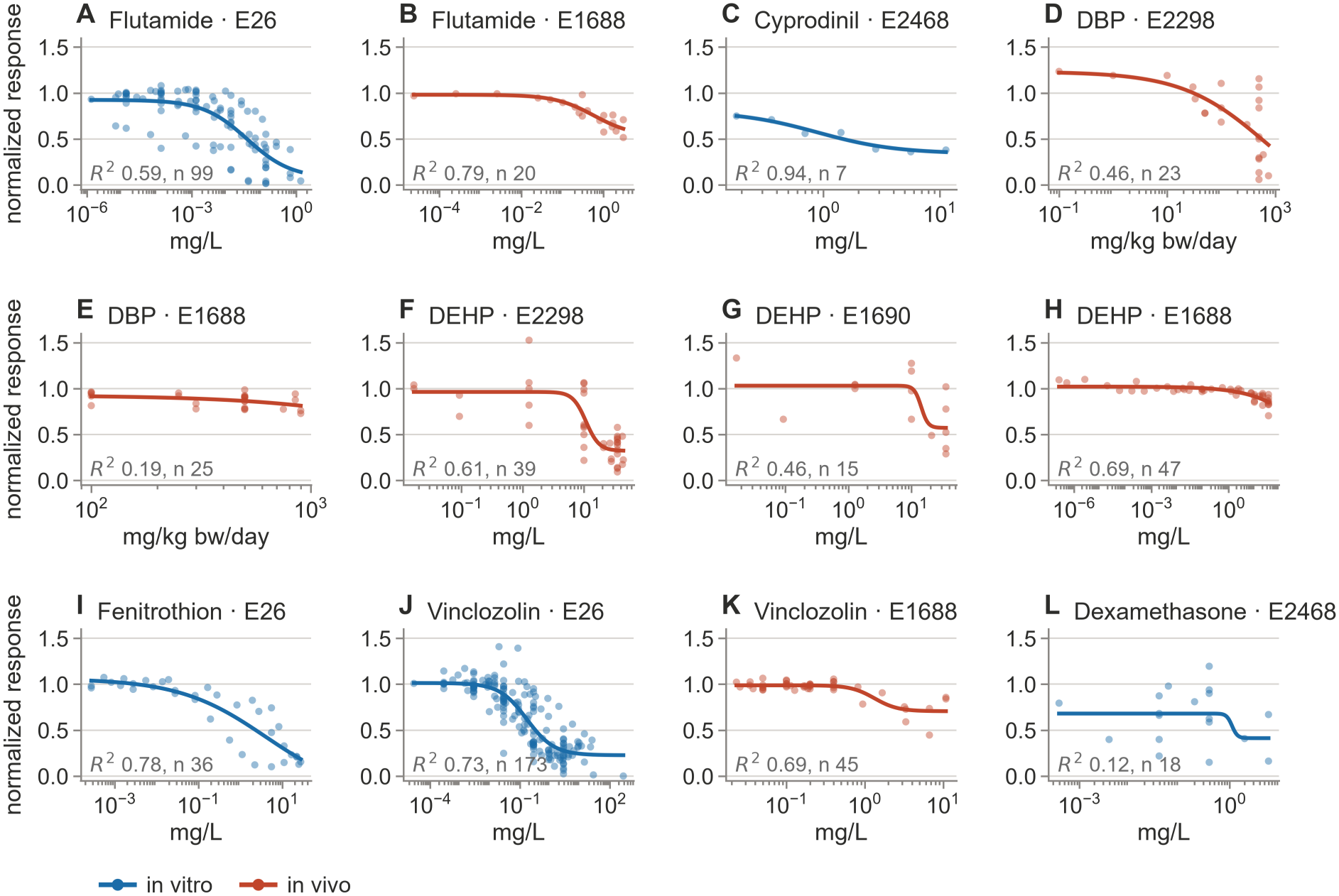
Fitted dose-response curves for 12 combinations of substances and events in the Build and Evaluation sets.

The evaluation of fenitrothion depended on the converted Tox21 data because the other AR assays did not cover the relevant exposure range. Omitting the seven DBP records with missing control entries affected only the dose-response curve for intratesticular testosterone. Both sensitivity analyses are described in the supplementary results. Overt general toxicity in dams or offspring can make it difficult to attribute shorter AGD to androgen disruption. Records for dose groups excluded on these grounds were unavailable, so we could not assess their influence on the fitted curves.

### 3.7 Empirical qKER development and evaluation

The available paired responses were sufficient to fit empirical models for five of the six KERs. Only the KER linking cellular testosterone (Event 2468) to intratesticular testosterone (Event 2298) lacked sufficient paired data for modeling. Figure 5 summarizes the fitted qKERs and their evaluation results. Predictive performance was expressed as skill, defined as the proportional reduction in RMSE compared with assuming no change from control. A positive skill value therefore indicates that the model improved prediction. Table S4 provides the fitted equations, their input ranges, and the evidence supporting the evaluation of each qKER.

**Figure 5.**
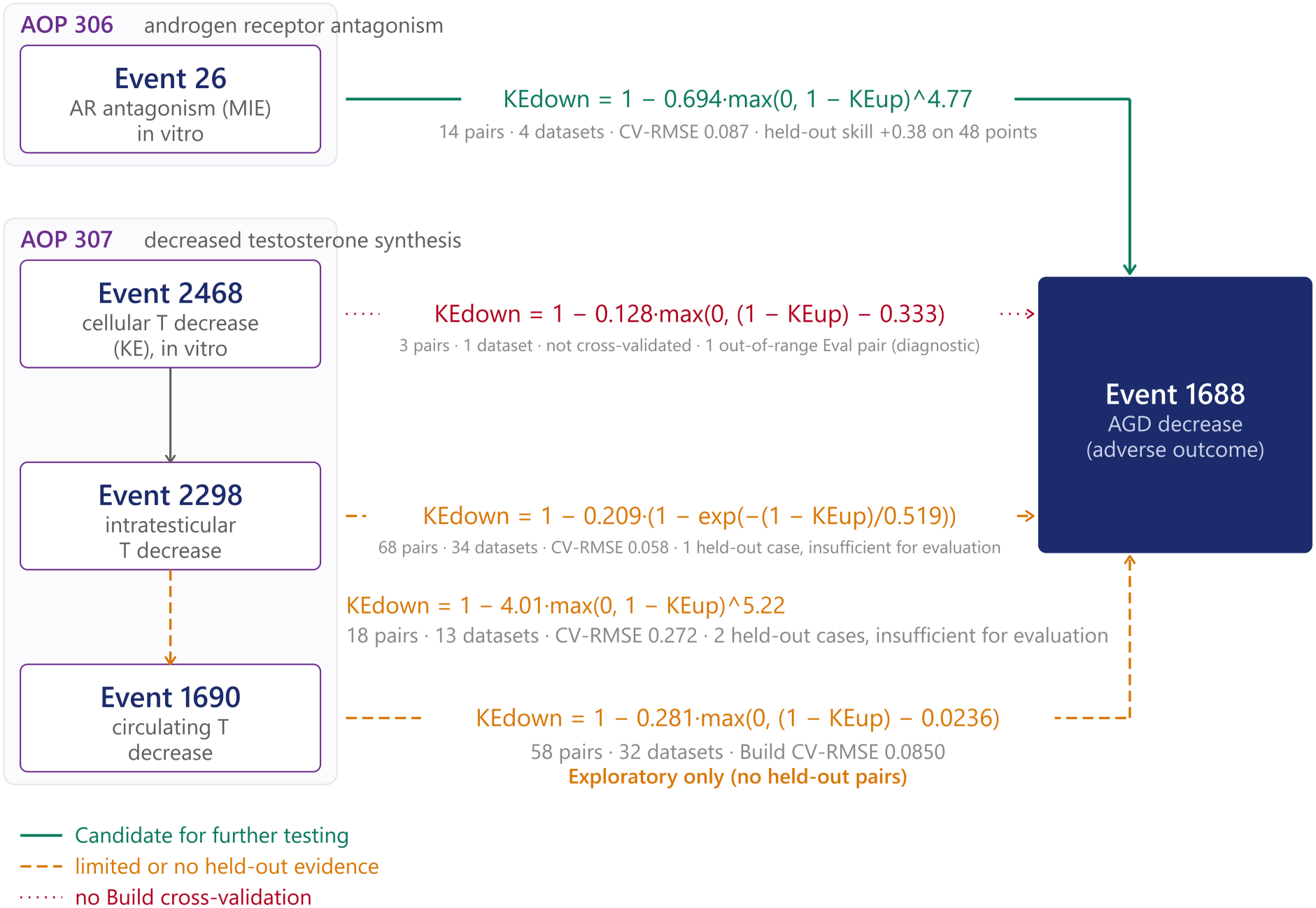
Fitted empirical qKERs, their equations, and evaluation results across the AOP network.

#### 3.7.1 Coverage of paired measurements

Of the 95 AGD records in the Build set, only 14 could be paired with AR responses at comparable exposures (Table S3). All 14 came from four flutamide datasets and required interpolation of the AR response. Across the AOP network, most pairs combined measurements from different studies. Some studies measured both KEs in the same dose groups, as Borch et al. (2006) did for intratesticular and circulating testosterone.

#### 3.7.2 Fitted qKERs and their use

For the AR-AGD qKER, the fitted equation was *d* = 1 − 0.6943 × [max(0, 1 − *u*)]^4.771^, where *u* represents AR activity relative to the assay control and *d* represents the predicted AGD index relative to the study control. Lower values of *u* indicate stronger AR antagonism. Across the 14 flutamide pairs, *u* ranged from 0.15323 to 0.92006. AGD was measured in two groups late in gestation, in two at birth, and in ten on postnatal day (PND) 1. The lowest index predicted within this range was 0.686, a 31.4% reduction from control. Cross-validation within the Build set gave an RMSE of 0.0869 for all 14 pairs and 0.1013 for the 10 pairs with upstream responses within the range of their respective training sets. The power equation performed best in both comparisons.

The remaining qKERs were described by power, saturating exponential, or threshold-linear equations. For the qKER linking cellular testosterone to AGD, all paired responses came from a single dataset, so cross-validation within the Build set was not possible. For the qKER linking circulating testosterone to AGD, the power equation ranked higher, but its exponent reached the lower bound of 0.05. The threshold-linear equation was therefore selected because it met the eligibility criteria. Its cross-validation RMSE was slightly lower than that of the training-mean reference (0.0850 versus 0.0856). Within the fitted range, this equation predicts no reduction in AGD when circulating testosterone is at or above approximately 97.64% of control. This qKER is intended for exploratory use only. The batch prediction tool returns no prediction outside the fitted range and provides no benchmark estimates for this KER.

#### 3.7.3 Held-out prediction of AGD

Among the five fitted qKERs, only the AR-AGD qKER had sufficient paired responses for a separate evaluation using the held-out substances (Figure 6). Using the AR dose-response curve for each substance, we predicted 48 AGD group means, including 45 for vinclozolin and three for fenitrothion. Measurements covered PND 0-4 (26 groups), PND 7-21 (20) and PND 57 (two). No suitable AR curve was available for dexamethasone. Compared with assuming no change from control, the model reduced RMSE by 38%, from 0.1322 to 0.0823. The 95% interval for this reduction was 27% to 53% when resampling the 18 datasets and 17% to 51% when resampling the eight experiments. In a separate retrospective comparison, the model reduced RMSE by 32% relative to using the pooled mean of all 48 observed AGD indices.

**Figure 6.**
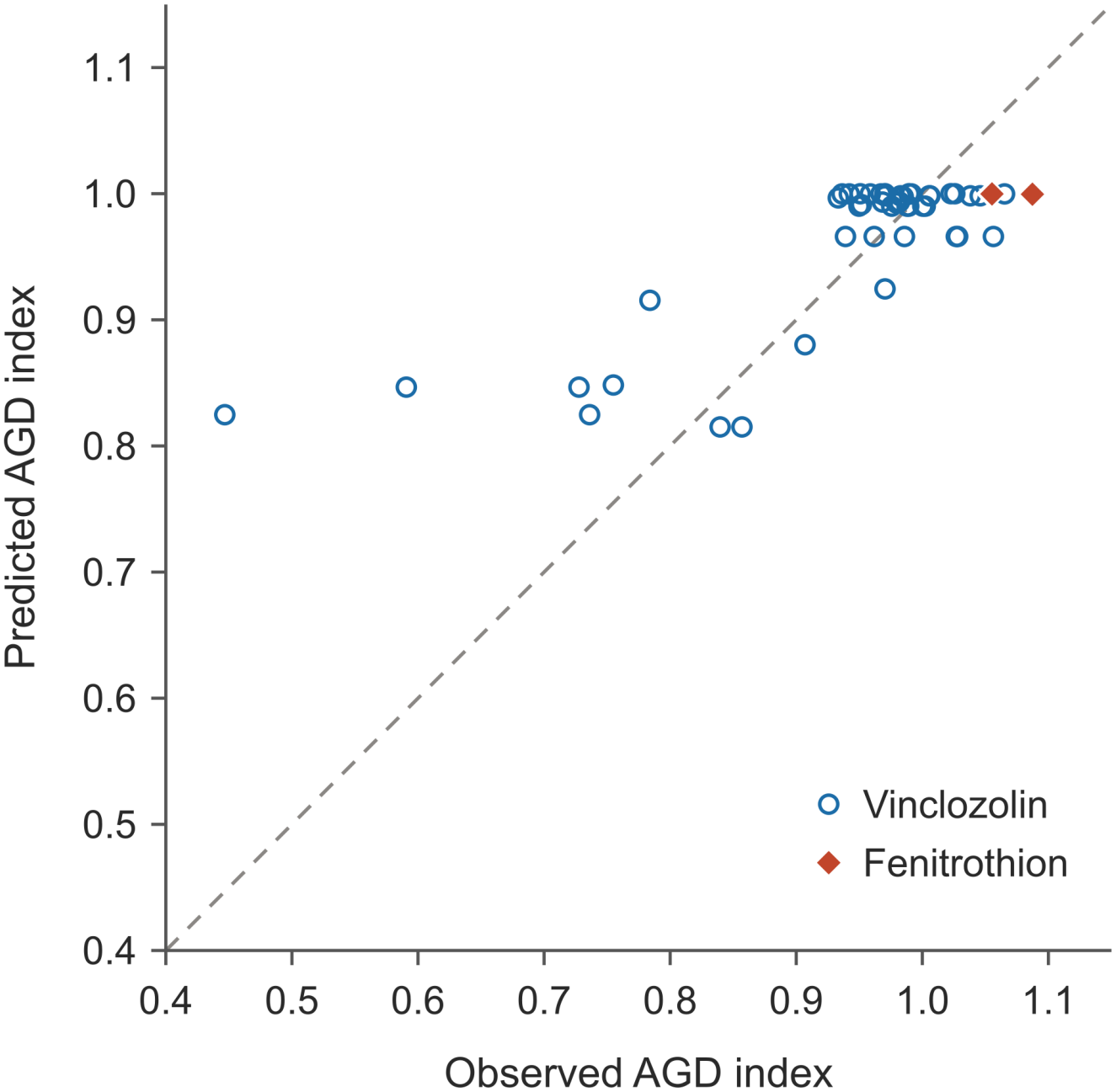
Observed and predicted AGD indices for vinclozolin and fenitrothion in the held-out evaluation of the AR-AGD qKER.

The improvement in predictive performance was attributable to vinclozolin, although the model underestimated the largest reductions in AGD. Two observed indices fell below the minimum prediction of 0.686. In all six vinclozolin groups with observed AGD indices below 0.80, the predicted indices exceeded 0.80. For fenitrothion, all three observed AGD indices exceeded 1. Two of these observations nearly overlap in Figure 6, where the dashed line indicates perfect agreement between observed and predicted values. For each of the remaining qKERs, no more than two cases met the evaluation criteria. None were available for the qKER linking circulating testosterone to AGD. Additional model comparisons and benchmark concentrations are reported in the Supplementary Information.

## 4. DISCUSSION

### 4.1 Data coverage, data quality, and critical gaps

Studies measuring AGD and those examining upstream KEs often tested different chemicals. Of the 95 AGD records in the Build set, 75 were for substances with no available measurements of AR antagonism (Event 26 to Event 1688). For cellular testosterone (Event 2468 to Event 1688), this number increased to 92 (Table S3). Considering all four KERs leading to AGD, the 95 records provided 380 potential record-KER combinations. For 213 of these, no measurements of the corresponding upstream KE were available for the same substance. Although interpolation can help match responses measured at different exposure levels, it requires an existing upstream dose-response curve (Section 3.7.1).

To address these gaps, studies designed to support qKER development should measure both KEs across overlapping exposure ranges, with sufficient dose groups and replicates to characterize each response. Reporting AGD and body weight by litter and clearly specifying the statistical unit would also help distinguish biological variation from differences in study design. Supplementary Methods S7 describes how the modular trajectories were used to simulate such study designs.

### 4.2 Factors influencing data pooling

Whether data from different studies can be pooled depends on the intended use of the model. The mixed-effects analysis examined how much AGD varied after accounting for administered dose (Section 3.5). For dose-response modeling, we examined how the selection of records influenced the fitted curves (Supplementary Methods S8). For qKERs fitted to pooled data, we assessed whether the models consistently overestimated or underestimated responses in particular groups of Build studies (Table S9).

Differences in body size complicate comparisons of AGD across studies. We therefore kept raw AGD and the anogenital index separate and distinguished published indices from those calculated from AGD and body weight. In the two pooled Build models linking intratesticular or circulating testosterone to AGD, differences in mean residuals between published and calculated indices fell in the borderline range defined in Table S9. We pooled age groups provisionally to retain the available measurements. The estimated differences between ages warrant further investigation. Differences across exposure windows were small. At the record level, adding MPW coverage lowered the Akaike information criterion (AIC) by just 0.26 and raised the Bayesian information criterion (BIC) by 2.71. The AIC rule cautions against routine pooling across windows. The residual comparisons describe how well the models fit the Build data. Determining whether pooling improves predictive performance would require comparing pooled and separate models using the same independent observations.

### 4.3 Translational models and their applicability domain

An administered dose and a nominal assay concentration may fall within similar numerical ranges but represent very different exposures. Expressing administered doses as estimated plasma concentrations allowed us to assess the extent to which *in vivo* exposures overlapped with the concentrations tested *in vitro*. The median conversion factors varied 162-fold across the six substances, and the numerical values increased for some substances and decreased for others (Figure 3). These differences illustrate why a single conversion factor would have been inappropriate.

The PBTK models provided estimates of maternal and fetal Cmax for 233 of the 236 dosed *in vivo* records in the source table and 225 of the 228 retained for analysis. Maternal Cmax was used as the exposure measure for 177 of the 228 records. The remaining 51 records were all for DBP. Because three lacked Cmax estimates, administered dose was retained for all DBP records to maintain a common exposure scale. Fetal Cmax was consistently lower than maternal Cmax, although the median fetal-to-maternal ratio ranged from 0.020 for flutamide to 0.97 for cyprodinil. Given this variation, using fetal concentrations would require refitting the qKERs. Neither maternal nor fetal plasma concentrations establish how much of the active compound reached the fetal target tissue.

All pairs used to fit the AR-AGD qKER came from flutamide studies. The pregnancy PBTK model predicted plasma concentrations of the parent compound. We applied the potency ratio of 20.7 from the MDA-kb2 assay to all AR assay data for flutamide (Supplementary Methods S2). The data were insufficient to verify that this ratio held across assays. Whether the adjusted assay concentration and maternal Cmax correspond to the same AR response remains uncertain. The adjustment does not indicate how much of the active metabolite forms *in vivo* or reaches the fetus. Using fenitrothion as a proxy for the pregnancy component adds uncertainty. Measurements of both compounds in maternal and fetal plasma after oral and subcutaneous dosing would help assess the relevance of maternal Cmax to fetal exposure.

### 4.4 Predictive performance and applicability of empirical qKERs

The AR-AGD qKER uses AR activity relative to the assay control to predict the AGD index in male rodent offspring relative to the study control. Its application requires evidence that AR antagonism is relevant during fetal development and that the measured AR response is comparable to those used for model development and falls within the fitted range (Table S4). The AR assay for the chemical of interest must also cover the concentration at which the prediction is made. When the starting point is an administered dose, conversion to an internal concentration requires a toxicokinetic model appropriate for the species, exposure route, and developmental stage.

#### 4.4.1 Predictive performance across chemicals

The evaluation examined how well a qKER developed using flutamide data could predict AGD responses to two other chemicals. For vinclozolin, the model improved prediction compared with assuming no change from control, although it underestimated the largest reductions in AGD (Figure 6). For fenitrothion, the two approaches gave similar prediction errors. All three observations for this substance came from a single dataset, and all exceeded the control value.

#### 4.4.2 Relevance of *in vitro* AR activity

The difficulty of predicting changes in AGD from *in vitro* AR activity has also been highlighted in a review of more than 250 studies covering approximately 60 potentially antiandrogenic chemicals (Gray et al., 2020). *In vitro* AR antagonist potency explained less than 6% of the variation in the dose associated with shorter AGD, whereas potency measured in a short-term *in vivo* assay in castrated adult rats explained approximately 85%. With only two chemicals available for evaluation in the present study, it remains difficult to determine how much of the observed predictive performance reflects the properties of these chemicals and how much reflects the broader challenge of relating *in vitro* AR activity to fetal development. Further studies could examine whether incorporating measurements of an intermediate KE *in vivo* improves the prediction of AGD from AR activity (Gray et al., 2019).

#### 4.4.3 Benchmark concentrations

For vinclozolin, the estimated nominal assay concentrations corresponding to 5% and 10% reductions in the AGD index were within a factor of approximately 1.3 of the modeled maternal plasma concentrations associated with the same reductions in animal studies. However, these estimates were sensitive to the choice of model equation. In a sensitivity analysis that excluded one Build publication at a time, a threshold-linear equation performed slightly better than the power equation. The resulting nominal assay concentration for a 10% reduction in AGD was 0.601 mg/L, approximately half the primary estimate (Supplementary Information). Deriving an administered-dose point of departure (POD) from either an assay concentration or a maternal plasma concentration requires a toxicokinetic model appropriate for the exposure route and developmental stage.

For DEHP, differences in study design influenced the fitted AGD curves, making it difficult to isolate the effect of body weight adjustment. The estimated EC50 values varied 393-fold across the fitted curves, but one estimate reached the upper bound imposed during fitting (Supplementary Methods S8, Table S10). This large difference therefore provides limited information about the contribution of body weight adjustment itself.

### 4.5 Uncertainties and limitations

The reliability of the empirical qKERs depends on the quality, comparability, and coverage of the available data. Differences in experimental design, exposure windows, assay systems, and the reporting of AGD limited the extent to which measurements could be combined. Even for the AR-AGD qKER, all paired responses used for model development came from flutamide, and the 48 AGD group means used for evaluation came from eight experiments involving only two other chemicals. The uncertainty interval obtained by resampling whole experiments therefore provides limited information about the expected prediction error for a new chemical. The evaluation combined several ages at AGD measurement and cannot establish accuracy at a particular age.

Further uncertainty arises from translating administered doses and *in vitro* concentrations to comparable exposure levels. Protein binding may differ between assay media and plasma. Total concentrations in maternal or fetal plasma may not reflect the amount of active compound reaching fetal tissues. Predictions may also be less reliable at doses well outside the range used to evaluate the PBTK models. Omitting the potency adjustment for flutamide or refitting the model using fetal instead of maternal plasma concentrations increased prediction error for the 34 cases common to all three analyses. However, all 34 cases came from vinclozolin groups with AGD values close to control, excluding all large reductions in AGD from this comparison. The available data are therefore insufficient to determine which exposure measure best represents fetal exposure.

Model predictions also depend on the fitted dose-response curves, the interpolation of upstream responses, and the choice of equation used to describe each qKER. Uncertainty in these estimates can propagate through successive steps of the modeling process. Assuming equal fetal weights in the Goto study had little effect on prediction. Excluding the fetal measurements changed the selected equation and the estimated benchmark concentration for vinclozolin (Table S13). In a separate check, the alternative equation selected by leaving out one publication at a time gave a 10% benchmark concentration for vinclozolin approximately half that estimated using the primary equation (Section 4.4.3). Because the fitted dose-response curves and qKER were held constant during resampling in the primary evaluation, the resulting intervals do not capture the full uncertainty associated with model development. These limitations are important when interpreting predictions for new chemicals. A small predicted reduction in AGD does not rule out a larger effect, and model predictions alone are insufficient to establish a hazard classification.

### 4.6 Path toward regulatory application

Of the five fitted qKERs, only the AR-AGD qKER had sufficient evidence to warrant further evaluation for chemical screening. An independent evaluation should cover a broad range of responses, including chemicals that exhibit AR activity without shortening AGD. Including such chemicals is essential for estimating how often a positive assay response would lead to an incorrect prediction of shorter AGD.

More complete reporting of experimental data could help address some of the current evidence gaps. Recording body weight alongside AGD allows adjustment for differences in body size, while detailed descriptions of experimental conditions help determine which studies can be combined. Of the 561 eligible records, 508 reported both a standard deviation and a standard error, although some of these estimates were unsuitable for precision weighting (Supplementary Methods S5). Assessing whether changes in two KEs are correlated within individual animals would also require paired measurements from the same animals. None of the studies reported such measurements.

For the qKER linking circulating testosterone to AGD, the available paired measurements were sufficient for model development, but none met the criteria for evaluation in other chemicals. Its current use is therefore limited to exploratory calculations within the fitted range, and no benchmark exposure can be derived from this model. Further literature searches may identify additional studies in which both KEs were measured. Where new experiments are needed, measuring both KEs across overlapping exposure ranges would facilitate the pairing of responses. The level of confidence required for regulatory application of qAOP models depends on the intended use. Chemical screening and prioritization can generally accommodate greater uncertainty than decisions concerning hazard classification or risk assessment (Perkins et al., 2019; Paini et al., 2022). With further validation, the AR-AGD qKER could help prioritize chemicals for more detailed assessment by linking observed AR antagonism to the predicted magnitude of AGD reduction. For ED hazard assessment, such predictions could also contribute to the weight of evidence supporting a biologically plausible link between endocrine activity and adversity, as required under the EU CLP Regulation (EC, 2023). This application would require greater confidence in the model’s predictive performance across chemicals and its applicability to different assay systems and exposure conditions.

## 5. CONCLUSIONS

Existing experimental data can be integrated to develop qAOP models, but their predictive capacity depends largely on the availability of comparable measurements across KEs, exposures, and chemicals. Our findings highlight the importance of evaluating cross-chemical transferability before applying qAOP models to new substances. The approach presented here can help determine where NAM data can support quantitative predictions of adverse effects, identify limitations to regulatory application, and guide future studies to improve model reliability.

## DATA AND CODE AVAILABILITY

Upon publication of the study in a peer-reviewed journal, we will make the harmonized dataset publicly available on Zenodo, the analysis code on GitHub, and the fitted models and their parameters on qAOPdb (https://qAOPdb.qAOPx.org). Sharing restricted records requires permission from the contributing authors. The public dataset will identify any records withheld and explain why.

To support FAIR data practices, we linked each record to an AOP-Wiki Event ID and documented its source, units, screening outcome, and reason for exclusion, where applicable. A data dictionary defines the variables.

## ACKNOWLEDGEMENTS

We thank colleagues and collaborators at the Norwegian Institute for Water Research (NIVA), Karolinska Institutet (KI), the Pere Virgili Health Research Institute (IISPV), and the Technical University of Denmark (DTU) for their support of this work.

## USE OF GENERATIVE AI

The authors used Claude Code (Anthropic) to help draft and edit the manuscript, develop scripts for figures and tables, and check references and reproducibility. They used OpenAI Codex to edit the text, prepare the AR-AGD evaluation figure, review and revise analysis scripts, rerun selected analyses, and verify the reported results. The authors developed the research questions, study design, manuscript structure, and scientific arguments. They directed and reviewed the AI-assisted work, checked the outputs against the underlying data, and made all scientific and editorial decisions. They take full responsibility for the content of the manuscript.

