## Supplementary Information for "Quantitative adverse outcome pathway modeling using heterogeneous data: Development and evaluation of models for androgen disruption leading to reduced anogenital distance"

**Contents**


Supplementary Methods S1. Literature search, screening and extraction

Supplementary Methods S2. Harmonization, corrections and exposure scales

Supplementary Methods S3. Toxicokinetic conversion by substance

Supplementary Methods S4. The hierarchical variance model

Supplementary Methods S5. Precision weighting and missing measures of variation

Supplementary Methods S6. Empirical fitting, modular trajectories, and evaluation

Supplementary Methods S7. Simulation of study designs

Supplementary Methods S8. Sensitivity to data selection and processing

Supplementary results and supporting material (Tables S1 to S13 and Figures S1 to S3)

Supplementary references


Supplementary Methods S1 to S8 describe data collection, processing, model fitting, and evaluation. The supplementary results include the empirical qKER specifications (Table S4), sensitivity analyses, and a comparison of empirical qKERs with trajectories derived from fitted dose-response curves.

#### Supplementary Methods S1. Literature search, screening and extraction

ECHA support documents identified the original DBP and DEHP studies. For the other substances, we screened titles and abstracts of English-language articles retrieved from PubMed for relevance to the AOP network (Table S1). We extracted only results that could be assigned to a KE. Two studies contributed previously unpublished data. In a prenatal DEHP exposure study in rats, circulating testosterone and AGD were measured in male fetuses on gestation day 21. A second study measured testosterone production in human H295R cells exposed to dexamethasone. We applied the same screening and harmonization procedures to these measurements as to those extracted from published studies.

**Table S1.** Substance assignments, literature search queries, and data sources.

| Substance | CAS | Target KER | Set | Source | Search date |
| --- | --- | --- | --- | --- | --- |
| Flutamide | 13311-84-7 | Event 26 → Event 1688 | Build | PubMed | 2025-10-14, 2026-02-13 |
| Search string, 2025-10-14: (((((flutamide[Title/Abstract]) OR (Eulexin[Title/Abstract])) OR (Niftolide[Title/Abstract])) OR (Drogenil[Title/Abstract])) OR (13311-84-7)) AND (androgen receptor antagonis*[Title/Abstract]) Search string, 2026-02-13: ((((flutamide[MeSH Terms]) OR (flutamide[Title/Abstract])) OR (13311-84-7[All Fields])) AND (androgen receptor antagonists[MeSH Terms])) OR (androgen receptor anatgonis*[Title/Abstract]) [sic: "anatgonis*" is misspelled in the source and is reproduced as run] | | | | | |
| Cyprodinil | 121552-61-2 | Event 2468 → Event 1688 | Build | PubMed | 2026-01-13 |
| Search string: ((((((((Cyprodinil[Title/Abstract]) OR (4-Cyclopropyl-6-methyl-N-phenylpyrimidin-2-amine[Title/Abstract])) OR (Unix[Title/Abstract])) OR (4-Cyclopropyl-6-methyl-N-phenyl-2-pyrimidinamine[Title/Abstract])) OR (121552-61-2)) AND (((testosterone[MeSH Terms]) OR (testosterone[Title/Abstract]) OR ("androgen synthesis"[Title/Abstract]) OR ("androgen production"[Title/Abstract]) OR ("steroidogenesis"[MeSH Terms]) OR (steroidogenesis[Title/Abstract]))) AND (((cells[MeSH Terms]) OR (cellular[Title/Abstract]) OR ("cell culture"[MeSH Terms]) OR ("in vitro"[Title/Abstract]) ) AND ((in vitro[MeSH Terms]) OR (in vitro[Title/Abstract])) [note in the source cell: cyprodinil, Filter: English] | | | | | |
| DBP | 84-74-2 | Event 2298, Event 1690 → Event 1688 | Build | ECHA support documents | n.a. |
| Search string: None (original studies identified from ECHA support documents) | | | | | |
| DEHP | 117-81-7 | Event 2298, Event 1690 → Event 1688 | Build | ECHA support documents | n.a. |
| Search string: None (original studies identified from ECHA support documents) | | | | | |
| Fenitrothion | 122-14-5 | Event 26 → Event 1688 | Evaluation | PubMed | 2025-10-14, 2026-02-13 |
| Search string: (((((fenitrothion[Title/Abstract]) OR (Phenitrothion[Title/Abstract])) OR (Methylnitrophos[Title/Abstract])) OR (Oleosumifene[Title/Abstract])) OR (122-14-5)) AND (androgen receptor antagonis*[Title/Abstract]) [note in the source cell: fenitrothion, Filter: English] | | | | | |
| Vinclozolin | 50471-44-8 | Event 26 → Event 1688 | Evaluation | PubMed | 2025-10-14, 2026-02-13 |
| Search string: (((((vinclozolin[Title/Abstract]) OR (Ronilan[Title/Abstract])) OR (Vinclozoline[Title/Abstract])) OR (Ornalin[Title/Abstract])) OR (50471-44-8)) AND (androgen receptor antagonis*[Title/Abstract]) [note in the source cell: vinclozolin, Filter: English] | | | | | |

| Substance | CAS | Target KER | Set | Source | Search date |
| --- | --- | --- | --- | --- | --- |
| Dexamethasone | 50-02-2 | Event 2468 → Event 1688 | Evaluation | PubMed | 2026-02-13 |
| Search string: ((((((((Dexamethasone[Title/Abstract]) OR (Decadron[Title/Abstract])) OR (Aeroseb-Dex[Title/Abstract])) OR (Cortisumman[Title/Abstract])) OR (50-02-2)) AND (((testosterone[MeSH Terms]) OR (testosterone[Title/Abstract]) OR ("androgen synthesis"[Title/Abstract]) OR ("androgen production"[Title/Abstract]) OR ("steroidogenesis"[MeSH Terms]) OR (steroidogenesis[Title/Abstract]) ) ) AND ( ( (cells[MeSH Terms]) OR (cellular[Title/Abstract]) OR ("cell culture"[MeSH Terms]) OR ("in vitro"[Title/Abstract]) ) AND ( (in vitro[MeSH Terms]) OR (in vitro[Title/Abstract])) | | | | | |
| Dexamethasone | 50-02-2 | Event 2298, Event 1690 → Event 1688 | Evaluation | PubMed | 2025-09-04, 2025-09-23 |
| Search string: (("dexamethason"[All Fields] OR "dexamethasone"[Supplementary Concept] OR "dexamethasone"[All Fields] OR "dexamethasone"[MeSH Terms] OR "dexamethasone s"[All Fields] OR "dexamethasones"[All Fields] OR "50-02-2"[All Fields] OR ("decadron"[All Fields] OR "dexamethason"[All Fields] OR "dexamethasone"[Supplementary Concept] OR "dexamethasone"[All Fields] OR "dexamethasone"[MeSH Terms] OR "dexamethasone s"[All Fields] OR "dexamethasones"[All Fields]) OR (("prednisolon"[All Fields] OR "prednisolone"[Supplementary Concept] OR "prednisolone"[All Fields] OR "prednisolone"[MeSH Terms]) AND "F"[All Fields]) OR "Aeroseb-Dex"[All Fields] OR "Fluormethylprednisolone"[All Fields] OR ("dexamethasone"[Supplementary Concept] OR "dexamethasone"[All Fields] OR "hexadecadrol"[All Fields] OR "dexamethasone"[MeSH Terms]) OR "Superprednol"[All Fields] OR "Visumetazone"[All Fields] OR "Cortisumman"[All Fields] OR ("dexamethasone"[Supplementary Concept] OR "dexamethasone"[All Fields] OR "methylfluorprednisolone"[All Fields] OR "dexamethasone"[MeSH Terms])) AND ("testosterone"[Supplementary Concept] OR "testosterone"[All Fields] OR "testosteron"[All Fields] OR "testosterone"[MeSH Terms] OR "testosterones"[All Fields] OR "testosterone s"[All Fields])) AND ((animal[Filter]) AND (male[Filter]) AND (english[Filter])) | | | | | |

*Note.* A second date marks an updated search. Editorial annotations in brackets are outside the query.

Two linked worksheets held the study details and the measurements, with one row per dose or concentration group in the measurement sheet. Each record listed the substance name and identifier, the KE, and either the species, strain, and life stage or the in vitro model. Exposure details included the dose or nominal concentration, its unit, and the route and timing of exposure. For each effect, the record specified how the study summarized the response, the reported variation, the number of experimental units, and any other details needed for interpretation. We standardized exposure and response units during extraction and again during preprocessing (Supplementary Methods S2).

Records were eligible for modeling if exposure was positive and the response could be expressed on the common scale. We excluded records flagged during initial screening and dose or concentration groups flagged for overt general toxicity or cytotoxicity. We assessed the calibration data separately (Supplementary Methods S2). Controls provided the reference for normalization but could not enter fits on a log exposure scale. Six exposed vinclozolin groups shared a control with a flutamide study in the Build set and were excluded from all primary analyses. Record identifiers link each fitted curve to its source measurements. Two pairs of DBP entries shared a

DOI, strain, dose, and control and exposed AGD means. We counted each group once, retaining the Gray entries because their exposure schedules agreed with the NTP review (NTP-CERHR, 2003, PDF pp. 72-73). The alternative entries (Wolf) differed in measurement age and, for one strain, in exposure window and control body weight. Both versions remain in the source table (doi:10.1177/074823379901500109).

#### Supplementary Methods S2. Harmonization, corrections and exposure scales

For concentrations reported in molar units, the first step was to express the values in µM. Values in µM or µmol/L required no change. We multiplied values in M or mol/L by 1e6 and divided values in nM by 1000. For log M and log µM, the corresponding expressions were 10^value × 1e6 and 10^value. Dividing a concentration in ng/mL by the molecular weight gave the value in µM. Concentrations already in mg/L required no conversion, as this was the common unit for in vitro and modeled internal concentrations. The common unit for administered dose was mg/kg body weight/day. Doses in µg/kg body weight/day were divided by 1000. For dietary exposures reported in ppm or as a percentage of the diet, the conversion to mg/kg body weight/day depended on assumptions about feed intake, so we used the conversion supplied with the data.

Expressing each response relative to its concurrent study control made it possible to compare results across laboratories and assays. The KEs and the AO are defined as decreases, so a lower normalized response indicates a greater effect.

Studies reported AGD in at least four ways. Some reported the distance itself or treated body weight as a covariate. Others divided the distance by body weight or by its cube root. The last measure, the anogenital index, provided a common basis for comparison. Because the normalized values in the source data referred to raw AGD, we normalized the index separately to each study’s control. Each record indicates whether the study reported the index or whether we calculated it from AGD and body weight. Section 3.4 examines differences between these groups.

Three adjustments to the measurement scales affected 130 of the 710 source records. In addition, we recalculated 84 anogenital indices and corrected the exposure series for 11 vinclozolin assay records. Separate columns preserve the original values, corrections, and conversion factors so that each adjustment can be checked or reversed.

All AGD measurements were from male offspring. In 17 flutamide and vinclozolin records, the mean male control index defined 1 and the mean female control index defined 0 (Hass et al.,

2007; Scholze et al., 2020). To express these indices relative to the male control alone, we used the female-to-male control AGI ratio from a separate experiment (Scholze et al., 2020, Table S5). The ratio was 1.23/2.13, or approximately 0.5775. Assuming a comparable ratio across studies, we calculated relative AGI as $0.5775 + 0.4225 \times$ the reported relative index. Eight records entered the primary analysis, three were controls, and six exposed vinclozolin groups shared a control with flutamide and were excluded. Six other records from two vinclozolin series carried the same flag but reported AGD in millimeters. For these two controls and four exposed groups, we used the indices calculated from AGD and body weight without this conversion.

Goto et al. (2004) measured AGD in fetuses after exposure on GD 6-17 and at birth after exposure on GD 16-21. The Methods give GD 20 for the fetal measurements and the caption to Figure 2 gives GD 21. We classified both dates as late gestation and the measurements at birth as perinatal (PND 0). The authors reported comparable fetal weights across dose groups. The extracted fetal weights matched the newborn weights, but we could not verify the fetal means by dose. We retained the extracted values, then repeated the AR-AGD analysis assuming equal mean fetal weights across doses. We also excluded the fetal groups and either refitted the power equation or repeated equation selection using only the remaining Build data (Table S13).

For the 99 flutamide AR records with positive concentrations, we divided the nominal assay concentration by 20.7. The adjusted values remain in mg/L of flutamide. This factor comes from the ratio of the fitted midpoints for flutamide and hydroxyflutamide, 3.43 and 0.166 µM, respectively, in the same MDA-kb2 assay (Gray et al., 2020, U.S. EPA dataset, doi:10.23719/1520150). Four of the 16 external observations carried cytotoxicity flags. With those observations omitted, the flutamide response never fell below 71% of control. The remaining observations therefore cannot establish a potency ratio at 50% of control. The factor estimates relative potency in the assay and gives no information about fetal exposure to the metabolite. No comparable calibration was available for vinclozolin.

The third adjustment concerned 14 records from 6 DBP and DEHP experiments in which a dosed group had served as the reference for normalization. After checking the values against the source workbook and notifying the contributing author, we divided each value by the normalized response of the zero-dose control in the same series. This gave all 6 controls a value of 1 on the corrected scale.

Exposure outside the gestational window for masculinization of the reproductive tract is not expected to change AGD (Welsh et al., 2008). This window extends from gestation day 15.5 to 18.5 post coitum in the rat and from day 14 to 17 in the mouse. For each in vivo study, we recorded whether the exposure period covered the full window, ended half a day early, overlapped in part for other reasons, or fell entirely outside it. We checked schedules that began before mating or at parental weaning against the study methods. Section 3.4 explains why these records were retained. The supplementary results under “Assay comparability and exposure timing” give the numbers in each category for the Build set.

#### Supplementary Methods S3. Toxicokinetic conversion by substance

All dosed in vivo records for a given substance had to share one exposure scale. Pregnancy PBTK models were available for cyprodinil, DBP, DEHP, dexamethasone, fenitrothion, flutamide, and vinclozolin, but only six substances had maternal Cmax estimates for every dosed record. Of the 85 source DBP records, 82 had a maternal Cmax value. These included 32 zero-dose controls recorded as zero and 50 of the 53 dosed records. The other three came from nonpregnant xenograft hosts, for which the pregnancy model could not represent exposure. Administered dose was therefore the exposure measure for all DBP records.

We developed pregnancy PBTK models for six of the seven substances, including DBP. A common whole-body rat model described gastrointestinal absorption and predominantly hepatic metabolism for cyprodinil, dexamethasone, flutamide, vinclozolin, and fenitrothion. The pregnancy model added the placenta, fetal plasma, fetal liver, the rest of the fetal body, and amniotic fluid. It accounted for changes in maternal plasma volume, hepatic metabolism, and placental transfer during gestation. For DEHP, we adapted a published human PBTK model (Sharma et al., 2018) to pregnant rats by replacing the physiological and biochemical parameters while retaining the original structure and mass-balance equations. We used fenitrothion as a proxy for the pregnancy component of the flutamide model. The available documentation did not specify which parameters were borrowed. We evaluated the PBTK models by comparing their predictions with experimental measurements from published studies.

The simulations covered GD 15.5 to 18.5 in rats and GD 14 to 17 in mice. Some rat output tables list GD 17 but do not specify whether Cmax refers to that day or the full window. Mouse predictions were available for DBP, DEHP, and vinclozolin. Where biochemical data for mice were lacking, the models combined mouse physiology and gestational timing with initial estimates of biochemical parameters from rats. These estimates have not been validated in mice. The models provided total plasma Cmax and the area under the plasma concentration-time curve (AUC) for both mother and fetus. AUC may be more informative for prolonged exposure. Where the models covered all dosed groups, the primary analysis used maternal Cmax. To assess how this choice affected the AR-AGD results, we repeated the analysis with fetal Cmax.

For flutamide, maternal Cmax refers to the parent compound. Of the 14 pairs used to fit the AR-AGD qKER, 10 came from oral gavage studies and four from subcutaneous injection studies. The models allow different administration routes, but the flutamide and dexamethasone output tables did not specify the simulated routes or dosing schedules. For flutamide, we used the same conversion for both routes, although the data could not establish whether they produced comparable internal exposures. The potency adjustment described in Supplementary Methods S2 applies only to the assay concentrations.

#### Supplementary Methods S4. The hierarchical variance model

The mixed-effects analysis used administered dose because all AGD records reported dose in the same unit. A B-spline described how AGD varied with log10 administered dose. The spline is linear in its parameters, allowing likelihood-ratio tests and interval estimates for variance ratios, but it does not yield an EC50. Potency estimates came from separate dose-response curves based on administered dose for DBP and estimated peak maternal concentrations for the other substances. With only 7 substances, the estimated variance between substances can be zero in some resamples. The interval for the corresponding share of the variance can therefore have a lower limit of zero. The point estimate and the ranking of the three variance components are more stable across resamples.

Dose ranges differed across studies. Without adjustment for dose, the variance between studies could reflect differences in the doses tested. After accounting for dose, we used maximum likelihood to compare models with different fixed effects when testing study factors. With the fixed effects held constant, we estimated the variance components by restricted maximum likelihood. In the model with age at measurement, one variance estimate was close to zero, which warrants caution in interpreting the likelihood-ratio test.

The broader inclusion criteria in the first sensitivity analysis yielded no additional records, so this analysis and the primary analysis both included the same 144 dosed AGD records. The second sensitivity analysis used the original normalized responses from each study. This also reversed the adjustment for eight male AGD indices originally standardized using male and female control values. To isolate the effect of replacing calculated indices with distances, we changed only those 94 records and kept all 50 published indices on the harmonized scale. A separate test examined the basis on which AGD was reported. For the main analysis of exposure timing, the window was GD 15.5 to 18.5 in both species. Exposure covered this window in full in 124 records, including 11 with dosing schedules recorded relative to mating or weaning, and incompletely in 20. With species-specific windows (S2), 132 records had full coverage and 12 had incomplete coverage.

Two bootstrap analyses, each with 300 draws, provided intervals for the shares of variance. The first drew simulated data from the fitted hierarchical mixed-effects model. The second resampled whole substances to account for the limited number available. We also varied the spline degrees of freedom from 3 to 5. We permuted four factors within substances 400 times each. For MPW coverage, we kept all doses and measurement ages from each study and dosing schedule together (46 blocks). For species, route, and AGD basis, we kept each study intact (43 substance-study blocks). This test assumes that blocks are exchangeable within a substance. In a separate check, we held the only study with both MPW categories fixed and shuffled the remaining studies as whole units.

#### Supplementary Methods S5. Precision weighting and missing measures of variation

Studies reported variation on the original measurement scale. If a study provided a standard deviation (SD) instead of a standard error of the mean (SEM), we divided the SD by the square root of the group size. To put the SEM on the scale used for fitting, we multiplied the reported or calculated SEM by the absolute ratio of the harmonized response to the original measurement. This ratio gives each dose group its own conversion factor when body weight enters the AGD calculation. The calculation treats the control mean and body weight as known.

Of the 561 eligible records, 440 provided a usable standard error. Among the other 121 records, 45 lacked a measure of variation, two reported an SD without a group size, and 49 reported zero variation. In 25 records the standard error exceeded the magnitude of the response. Twenty of these were percent changes close to zero. The other five may have reported variation in a different unit. For all 121 records, we estimated the standard error from the median coefficient of variation for the corresponding KE. A lower limit of 2% of the control value restricted the influence of very small standard errors.

#### Supplementary Methods S6. Empirical fitting, modular trajectories, and evaluation

For each substance, we paired a measured downstream response with the upstream response at the same exposure. When several upstream measurements matched, we used their mean. When none matched, we interpolated along the fitted upstream curve within its tested range. For Build pairs only, we also used the fitted asymptote beyond the tested range if the response fitted at the nearest endpoint differed from the asymptote by less than 0.05. All such exposures were below the tested range. We rounded both responses in each pair and the AR input for evaluation to five decimal places. Fitting required at least three Build pairs. Cross-validation required at least three completed leave-one-dataset-out folds. If cross-validation was infeasible, we ranked eligible fits by residual sum of squares. In a tie, we chose the equation with fewer parameters. In post hoc checks of the AR-AGD model, we omitted one dataset or publication at a time and scored only inputs within the range of the remaining data. For the two KERs involving circulating testosterone, we repeated selection after removing the three DBP xenograft-host records, retaining administered dose as the exposure scale for DBP.

The trajectory approach used fitted curves for both KEs. This allowed us to pair estimated responses even when studies measured the two KEs at different exposures (Table S12). For each Build substance with two suitable dose-response curves, we evaluated both curves at 300 logarithmically spaced exposures within their overlapping range. The paired estimates traced a trajectory describing the downstream response as a function of the upstream response. We compared these predictions with measured outcomes. When applied to another substance, the trajectory retained the downstream curve of the Build substance. Table S11 summarizes the five trajectories, and Figure S2 compares them with the empirical qKERs.

Jarzina et al. (2022) and Di Tillio et al. (2026) paired estimates from fitted concentration-response curves at common concentrations. Zgheib et al. (2019) derived a relationship between key events by solving their fitted dose-time-response models for the common exposure. In an analysis of published in vitro data, Winkelman et al. (2026) reported pairs predicted from fitted curves alongside experimentally matched pairs.

Two equations summarize the shape of each trajectory. The $R^2$ for each equation measures its agreement with the trajectory. Table S11 also reports the lower $R^2$ of the two source curves. The linear equation is $d = a + s \cdot u$, where $s$ is the slope reported below. The Hill equation uses the upstream decrement $\delta = \max(10^{-9}, 1 - u)$ and gives $d = 1 - Dmax \cdot \delta^n / (K^n + \delta^n)$. The small lower bound keeps the power defined when the upstream response exceeds control. Both equations were fitted by least squares, with upper limits of 1.5 for Dmax and 10 for $K$ and a range of 0.1-20 for $n$. We flagged Hill fits if $K$ exceeded 9.99 or $n$ fell below 0.11 or exceeded 19.9. The evaluation used the trajectory itself.

To assess how uncertainty in the fitted curves affected trajectory predictions, we refitted the Build curves and the upstream curves for Evaluation substances in up to 800 bootstrap draws, keeping the measured outcomes fixed. For analyses with fixed curves, we resampled datasets or exposure-matched pairs 4,000 times. Each of the 4,000 samples for the primary AR-AGD interval comprised 18 datasets drawn with replacement. A separate analysis kept all measurements from each experiment together, including those made at different ages. We enumerated all possible samples of eight experiments drawn with replacement and weighted each by its sampling probability. Predictions from the two methods remained paired throughout. The 2.5th and 97.5th percentiles defined the interval limits.

The available measurements determined how each held-out substance contributed to evaluation. When both KEs had fitted curves, we could compare the substance’s own response-response relationship with the one predicted from Build. When an upstream curve and measured downstream responses were available, the curve supplied an upstream estimate at each exposure with a downstream measurement. This approach allowed the largest number of comparisons with measured outcomes. When both KEs had been measured at the same exposure, we used the observed pair. A single eligible pair could contribute to the pooled score with the curves held fixed. A separate performance estimate required at least three cases. Without a usable pair, the KER could not be evaluated for that substance.

### Supplementary Methods S7. Simulation of study designs

The simulations examined how much evidence a qKER might need to predict responses in a new substance. We held out each simulated substance in turn and compared predictions with a reference specific to that substance, the mean of its fitted downstream responses across the evaluation grid. For each repetition, we averaged the skill scores across the folds that could be evaluated. A design met the criterion if this average exceeded zero in at least 80% of scored repetitions. The analysis of the 50 observed cases used a different reference, a single mean pooled across all three held-out substances. With the curves held fixed, skill relative to this pooled mean was +0.181, and the interval included zero.

Each repetition represented a new population of substances. Potencies drawn over two orders of magnitude determined the positions of the dose-response curves. KER slopes drawn from a lognormal distribution around a common value determined how strongly the downstream response changed with the upstream response. For each substance, the same four-parameter model used for fitting generated upstream responses on an exposure grid centered on that substance’s potency. The downstream response was one minus the product of the substance’s slope and the decrease in the upstream response. Both responses included independent normal error with a residual scale of 0.177 of control estimated from Build. We fitted both simulated studies under the same minimum-exposure rule and excluded the repetition if either fit failed.

The eight fitted Build curves provided estimates of residual spread and a representative study design. Taking the integer part of the median number of exposure levels per curve (10.5) and rounding the median number of records per level (2.30) to the nearest whole number gave 10 levels and two records per level. All simulated substances shared an upstream curve shape, with the exposure grid centered on each substance’s potency. Estimating how KER slopes vary across substances would require measurements of both KEs in several substances. Only the KER from Event 2298 to Event 1688 had trajectories for two Build substances. These data were insufficient to estimate the spread of the slopes, so we compared two assumed values on the log scale, 0.15 and 0.3. The results depend on these assumptions.

For each held-out substance, we averaged the trajectories of the remaining substances at 200 points spanning the fitted upstream range of the held-out substance. Each trajectory covered only exposures tested for both KEs. At grid points outside an individual trajectory’s range, we used its nearest endpoint. We compared the resulting predictions with the fitted downstream responses of the held-out substance. Skill equals one minus the ratio of the model RMSE to the RMSE obtained by predicting the mean response for that substance. A repetition counted as successful if mean skill across the folds that could be scored exceeded zero.

Both simulations used 60 repetitions per design and seed 20261118. The first allowed the total number of observations to increase as the number of substances (2, 3, 4, 6) and records per dose level (2, 4, 6, 9) varied. The second fixed the number of substances at four and allowed 16, 24 or 48 simulated observations per event and substance. Each exposure level received the same whole number of replicates, leaving any remainder unused. Only allocations with at least two replicates per level qualified for testing. An observation represents a response measurement, which may be a group mean.

The simulations assumed that the downstream response changed in proportion to the upstream change from control. Because they allowed for differences between substances but omitted differences between studies of the same substance, the simulations may underestimate how much evidence is needed when measurements come from several studies. The design criterion applies only to the conditions simulated.

#### Supplementary Methods S8. Sensitivity to data selection and processing

Decisions about which records to combine and how to express the measurements can affect model estimates. This source of uncertainty differs from sampling uncertainty, which reflects the precision of estimates given the available records. We examined four choices for each record. These concerned pooling across species (including the host species of cell lines), expressing AGD, treating testosterone production and content as the same KE, and combining routes of administration. We refitted each curve under every eligible combination and recalculated the slopes. As the published evidence did not favor any one choice, we gave the alternatives equal weight in 4,000 Monte Carlo draws. These weights do not indicate how likely each choice is to be correct. A separate sensitivity analysis weighted each normalized mean by its inverse variance (Section 2.6). Supplementary Methods S7 describes the common upstream curve shape, substance-specific dose grids, and Build estimates used in the study design simulations.

### Supplementary results

#### *Sensitivity to data selection*

Both sampling and record selection can affect the fitted curves. To separate these sources of uncertainty, we refitted the curves wherever a different selection of records was possible. Separate analyses addressed the exposure scale, the weight assigned to each measurement, and the timing of exposure. Table S2 retains the original, nonconsecutive identifiers for the sources of uncertainty.

**Table S2.** Data-handling choices and sources of structural uncertainty.

| ID | Kind | Priority | Element varied | Current handling |
| --- | --- | --- | --- | --- |
| U01 | structural | high | Cross-study pairing of upstream and downstream | The modular approach traces two fitted curves and checks the resulting trajectory against observed pairs. The empirical approach fits paired responses directly. |
| U02 | structural | high | QIVIVE bridge from in vitro to in vivo | We did not adjust for protein binding. For flutamide, we assumed that the potency-adjusted assay concentration was comparable to the total maternal plasma Cmax of the parent compound. |
| U03 | structural | high | Substance and exposure level are the only matching keys | Responses were matched by substance and exposure. Species, strains, and routes could differ. |
| U04 | quantified | high | Species mixed within one KE | Rat and mouse AGD records are pooled. |
| U05 | quantified | high | AGD body-weight basis mixed within one KE | The pooled analysis includes both published and calculated indices. The agd_basis field distinguishes the two. |
| U06 | quantified | high | Route of administration and AGD basis in flutamide studies | Of the 20 flutamide AGD records, all 12 oral gavage records used a published index and all 8 subcutaneous records used a calculated index. Route and index calculation are therefore inseparable. The same dose conversion was used for both routes. Its suitability for subcutaneous dosing is uncertain. |
| U07 | quantified | medium | Endpoint definition mixed within one KE | Both definitions are pooled after control normalization. |
| U08 | quantified | medium | in vivo and ex vivo measurements pooled | The pooled data include both types of measurements. The study_design field distinguishes the two. |

| ID | Kind | Priority | Element varied | Current handling |
| --- | --- | --- | --- | --- |
| U09 | quantified | medium | In vitro assay systems and cell species pooled | The n_models_pooled field gives the number of reporter systems combined. Yeast assays were excluded before pooling. |
| U10 | recorded | high | Exposure window versus the masculinization programming window | Exposure timing was recorded for analysis (Section 3.5) but did not determine eligibility. |
| U11 | recorded | medium | Measurement timepoint spread | The data include the time of measurement. The model does not use it. |
| U12 | recorded | medium | Strain mixed within one KE | The data include strain information. The model does not use it. |
| U13 | recorded | medium | Statistical unit: litter versus pup | Each group mean carried equal weight in the primary fits. A separate analysis weighted the means by precision. |
| U14 | not recorded | low | Variables the extraction template did not capture | Recovering these variables would require consulting the original publications. |
| U16 | structural | informational | Exposure-axis scale and the qKER slope | Cross-layer comparisons use the translated exposure scale. DBP remains on the administered-dose scale because modeled concentrations do not cover all its dosed records. |
| U17 | quantified | high | The curves’ own uncertainty, carried through the composition | Resampling Evaluation datasets with the qKER and upstream curves fixed gave the empirical AR-AGD interval. A separate analysis assessed how curve uncertainty affected the trajectories (Supplementary Methods S6). |

Across alternative fits, the EC50 varied less than fivefold for seven of the 10 curves. The largest shifts all occurred in AGD curves, with EC50 estimates varying 8.6-fold for vinclozolin, 16-fold for flutamide, and 393-fold for DEHP (Table S10). For vinclozolin, the slope of the trajectory from AR antagonism to AGD ranged from 0.155 to 0.605 across 12 combinations of data-handling choices. Giving each alternative equal weight yielded a median skill of +0.165 for vinclozolin relative to predicting no change (central 95% range −0.043 to +0.460). A separate bootstrap analysis of 50 cases across three substances held the curves fixed and gave an interval of +0.068 to +0.438. The analysis of precision weighting follows below.

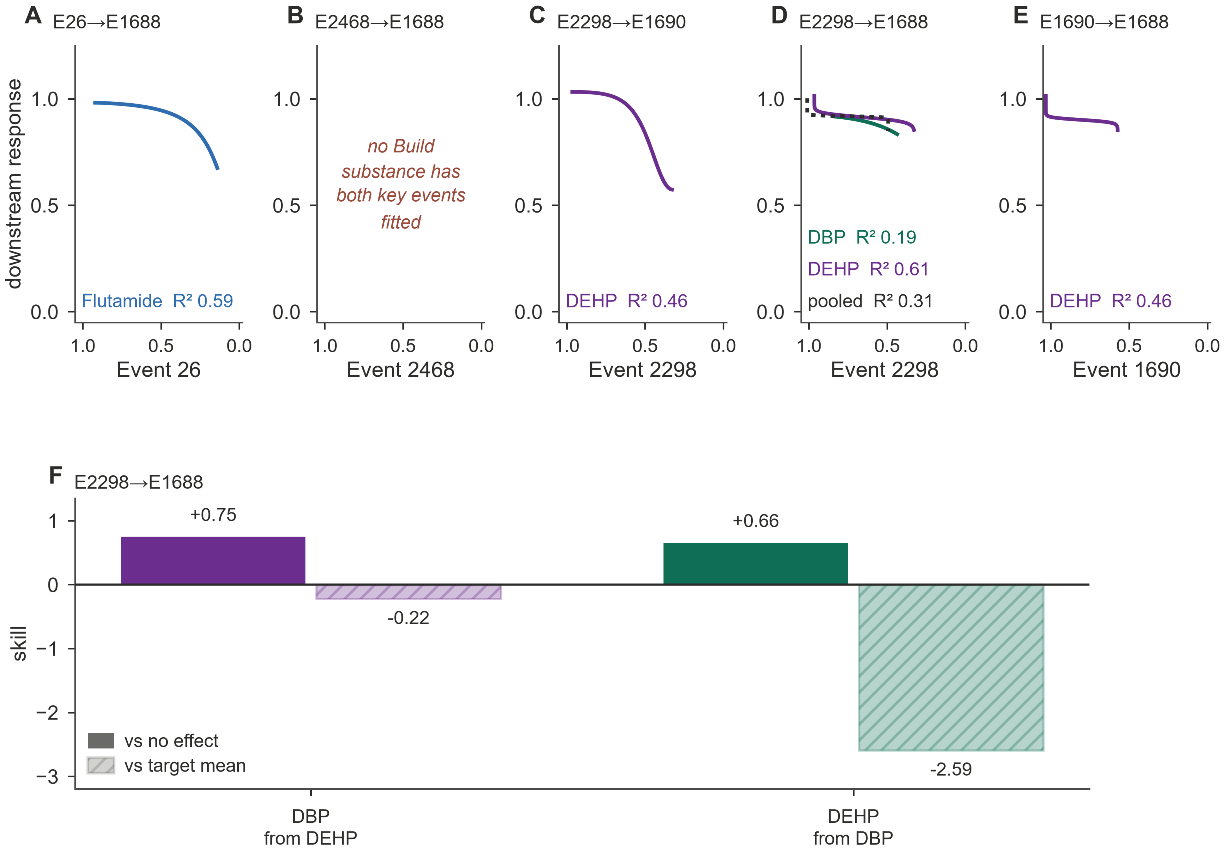


**Figure S1.** Modular trajectories and transfer performance between Build substances.

**Table S3.** Availability of upstream responses for pairing with Build AGD records.

| KER | Build AGD | Pairable | Measured | Interpolated | Plateau | Never tested | Out of range |
| --- | --- | --- | --- | --- | --- | --- | --- |
| Event 26 to Event 1688 | 95 | 14 | 0 | 14 | 0 | 75 | 6 |
| Event 2468 to Event 1688 | 95 | 3 | 0 | 3 | 0 | 92 | 0 |
| Event 2298 to Event 1688 | 95 | 68 | 39 | 17 | 12 | 23 | 4 |
| Event 1690 to Event 1688 | 95 | 58 | 31 | 15 | 12 | 23 | 14 |

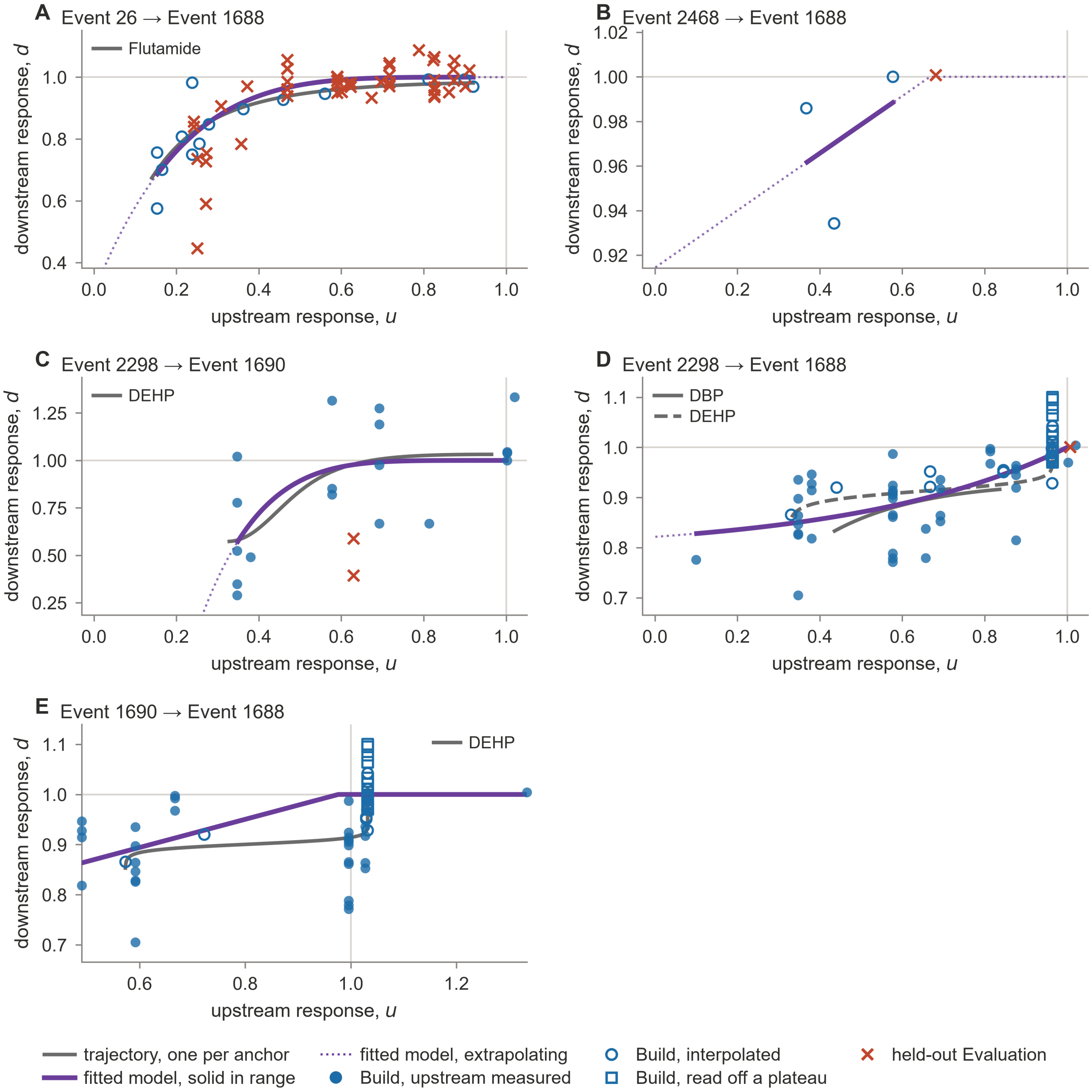


**Figure S2.** Empirical models and available modular trajectories for five quantitative key event relationships.

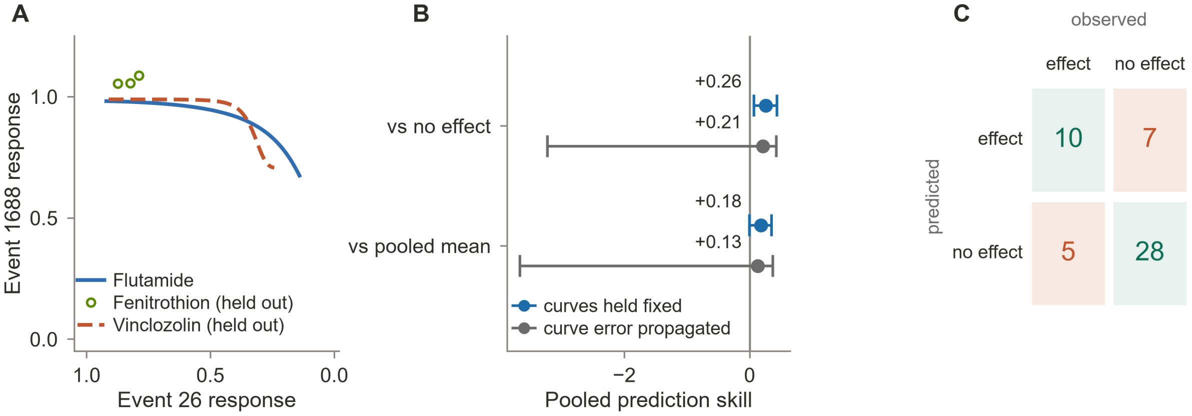


**Figure S3.** Trajectory predictions, the effect of curve uncertainty on predictive skill, and classification of 50 held-out cases.

##### *Assay comparability and exposure timing*

Data on AR antagonism (Event 26) came from 13 assay systems. For vinclozolin, assays with labels beginning with CHO (41 records) gave an EC50 of 0.160 mg/L, compared with 0.171 mg/L for other mammalian reporter assays (132 records), a ratio of 0.94. Hamster cell lines occurred in both groups, so the comparison could not isolate the effect of host species. Fitting separate curves by cell species produced larger shifts in EC50, particularly for flutamide (Table S10). Without yeast assays in the analysis, we could not assess whether their results could be pooled with those from mammalian systems.

Among 175 in vivo Build records, exposure spanned the full masculinization programming window for the species in 129, ended half a day before the window closed in 29, had other partial overlap in 13, and fell entirely outside it in one. The remaining three came from a xenograft study in nonpregnant hosts, for which the same gestational window could not be assigned. Under the more lenient exclusion rule, we kept the 29 half-day exceptions along with the 129 records with full coverage. $R^2$ increased for four of the six in vivo Build curves and decreased for two. For flutamide, $R^2$ for AGD (Event 1688) rose from 0.79 to 0.93. A stricter cutoff that excluded rat studies with dosing through gestation day 18 would disproportionately affect intratesticular testosterone, which accounted for 25 of the 29 borderline records. Given this imbalance and the screening criteria applied during data collection, we confined this check to Build and retained the original rule.

Tox21 reported activity relative to a positive control, with some values below zero. We converted each percentage to the common response scale by dividing it by 100 and adding 1. Three observations supported this interpretation. At the lowest concentration in each of the six datasets, the converted response was between 0.95 and 1.01 of control, as expected at concentrations too low to cause appreciable antagonism. Separate fits to Tox21 data and to other Event 26 assays for each of the three substances gave Tox21 EC50 estimates ranging from 0.45 to 2.6 times those from the other assays. The alternative interpretation yielded no fit for two substances and a twentyfold discrepancy for the third. The main analysis therefore included the converted records. “Effects of record selection on fitted curves” and “Effects of record selection on evaluation” describe the consequences of excluding them.

##### *Effects of record selection on fitted curves*

The main analysis included two groups of records originally excluded because of their reporting format. To assess their influence, we omitted each group in turn. A third group remained excluded on scientific grounds (Section 2.6), and the original records were unavailable for a sensitivity analysis. Omitting the 89 in vitro records reported as percent changes affected 3 curves across the Build and Evaluation sets. For fenitrothion, the Event 26 EC50 shifted from 4.05 to 1.58 mg/L, outside the remaining test range. The lowest concentration tested in the high-throughput assay was four orders of magnitude below that in the other assays. Its range covered the estimated internal concentrations associated with the three AGD measurements (0.062 to 0.186 mg/L), making it possible to evaluate this KER for fenitrothion (Section 3.7). Including all 36 records reduced $R^2$ for Event 26 from 0.997 for the six records already on the common scale to 0.785. Differences between laboratories could account for this drop, which by itself does not indicate an error in the conversion.

Omitting the seven records from dataset DBP_03 affected only the DBP curve for intratesticular testosterone (Event 2298). $R^2$ fell from 0.459 to 0.346, and the lowest tested dose rose from 0.1 to 33 mg/kg body weight/day. Although Event 2298 contributed to the evaluation, skill for the modular analysis with fixed curves remained +0.257. Dose groups flagged during screening for overt general toxicity in dams or offspring were excluded before the analysis table was compiled. We could not assess how including these groups would have affected the curves or the held-out result.

##### *Data supporting each qKER and trajectory*

Slopes for the four Build trajectories ending at AGD ranged from 0.19 to 0.27. The steepest slope was for flutamide (Event 26 to Event 1688, 0.27) and the shallowest for DEHP (Event 2298 to Event 1688, 0.19). At the highest exposure common to both DEHP curves, fitted AGD was still about 0.85 of control, consistent with an AGD EC50 outside the tested range. Resampling the datasets for the two curves in each trajectory gave intervals spanning factors of 3 to 75. All four intervals covered 0.14 to 0.33, a range containing the four AGD slope estimates. The data are consistent with one common slope but do not rule out differences among trajectories. The estimated slope for the intermediate testosterone KER was higher (0.64 versus 0.19 to 0.27 for KERs ending at AGD), but the overlap between intervals leaves the relative strength of these KERs uncertain.

**Table S4.** Empirical model parameters, fitted input ranges, and evaluation evidence.

| KER | Family | Parameters | Input range | Build pairs / datasets | Evaluation evidence | Limits and cautions |
| --- | --- | --- | --- | --- | --- | --- |
| Event 26 to Event 1688 | power | $a = 0.6943$, $p = 4.771$ | 0.15323-0.92006 | 14 / 4 | 48 cases, 18 datasets, two substances. Vinclozolin supplied 45 cases. | For further testing only. All fitting pairs came from flutamide. The model underestimated large reductions in AGD. |
| Event 2468 to Event 1688 | threshold-linear | $s = 0.1282$, $dec0 = 0.3328$ | 0.36731-0.57736 | 3 / 1 | No eligible cases in range | One out-of-range evaluation diagnostic. One Build dataset, so no Build cross-validation. |
| Event 2298 to Event 1690 | power | $a = 4.012$, $p = 5.22$ | 0.34737-1.02069 | 18 / 13 | Two eligible direct cases | Too few cases to estimate performance separately. Extrapolating to $u = 0$ gives an implausible response of −3.01. |
| Event 2298 to Event 1688 | exp. saturating | $Dmax = 0.2087$, $k = 0.5186$ | 0.09950-1.02069 | 68 / 34 | One eligible direct case | Too few cases to estimate performance separately. |
| Event 1690 to Event 1688 | threshold-linear | $s = 0.2810$, $dec0 = 0.02360$ | 0.4902-1.33333 | 58 / 32 | No held-out pairs. Build CV-RMSE was 0.0850. | Exploratory only. Within the fitted range, $d = 1$ when $u$ is at least about 0.9764. No benchmark exposure. |

*Note.* Both $u$ (upstream) and $d$ (downstream) are relative to their controls. For AR-AGD, $u$ is remaining AR activity and $d$ is the predicted AGD index in male rodent offspring. Lower $u$ indicates stronger antagonism. Test this model only when AR antagonism is relevant during fetal development and $u$ is comparable to the responses used for fitting and within their range. Use the chemical’s own assay curve within its tested range. Starting from a dose also requires a toxicokinetic model for the species, route and developmental stage. The power equation is $d = 1 - a \times \max(0, 1 - u)^p$. The threshold-linear equation is $d = 1 - s \times \max(0, 1 - u - dec0)$. The saturating exponential is $d = 1 - Dmax \times [1 - \exp(-(1 - u)/k)]$.

Several studies included too few exposure levels to fit a trajectory, irrespective of the number of animals tested. In three of eight substance-KER combinations, one KE lacked a fitted curve. The three cyprodinil AGD records covered three exposures, and the three DBP records for circulating testosterone covered only one. Neither met the minimum of four distinct exposures per curve. The gap prevented one trajectory for cyprodinil and two for DBP because circulating testosterone was downstream in one KER and upstream in the other. For Event 2468 to Event 1688, the data supported only the paired-response model based on three cyprodinil observations.

A trajectory requires fitted curves for both KEs in the same Build substance. Five trajectories met this condition across four KERs. Event 2298 to Event 1688 accounted for two trajectories. Event 26 to Event 1688, Event 1690 to Event 1688, and Event 2298 to Event 1690 each accounted for one.

##### *Sensitivity to precision weighting*

With equal weights, a group mean based on twenty animals contributes as much to a curve as a mean based on four. Weighting by precision gave some records much greater influence. The median ratio of the largest to the smallest weight within a curve was 229, and the maximum was 4,414. EC50 changed more than twofold for 4 of the 12 curves. Across all curves, weighted estimates ranged from 0.036 to 1.29 times the unweighted estimates. Each fit performed better by its own criterion, so fit quality alone offered no basis for choosing between them. Potency estimates are particularly difficult to interpret when a few precise measurements dominate the fit.

Weighting had less effect on KER slopes than on potency. Five of the six slopes in Table S10 came from Build substances and one from vinclozolin in the Evaluation set. Two slopes changed by at most 0.04, a small shift compared with the width of the bootstrap interval for the flutamide slope from Event 26 to Event 1688 (0.085 to 1.395). A slope reflects changes in both curves over the exposure range they share, whereas potency depends on the midpoint of a single curve.

##### *Prediction errors and evaluation samples*

The primary evaluation included 48 AGD group means for the AR-AGD qKER (Event 26 to Event 1688). Vinclozolin contributed 45 group means and had fitted curves for both KEs. Fenitrothion contributed three group means at exposures covered by its fitted AR curve. The three pooled comparisons included the same 48 group means and additional measurements for dexamethasone. The totals of 50, 51, and 52 cases reflect how these additional measurements were paired and counted. A case refers to a comparison for a particular KER, so the same measurement can contribute to more than one case.

The 50-case trajectory evaluation included 49 AGD group means and one circulating testosterone value (Figure S3). Dexamethasone contributed one AGD group mean and the average of two circulating testosterone measurements at the same exposure. Both were paired with intratesticular testosterone. With the curves held fixed, skill was +0.257 relative to predicting no change and +0.181 relative to the pooled mean. Only the interval for the first comparison excluded zero. Refitting the Build curves and the upstream curves for Evaluation substances widened both intervals. Across 693 draws, median skill was +0.209 (95% interval −3.228 to +0.428) relative to no change and +0.128 (−3.663 to +0.369) relative to the pooled mean. Panel C uses 0.95 of control as the cutoff for an effect.

Counting the two circulating testosterone measurements separately gave 51 cases that both methods could score. Relative to no change, skill was +0.2295 (95% interval 0.086 to 0.425) for the empirical qKERs and +0.2081 (0.060 to 0.381) for the trajectories. Relative to the pooled observed mean, the corresponding scores were +0.1448 and +0.1211. The empirical analysis also paired the same dexamethasone AGD group mean with cellular testosterone (Event 2468 to Event 1688). This additional case brought the total to 52 cases from 21 datasets and three substances. The upstream response fell outside the fitted range, so this calculation served only as a diagnostic. Including it left skill relative to no change and its interval unchanged at the precision reported. For dexamethasone, skill relative to no change was +0.04 for intratesticular to circulating testosterone (two observations) and −1.42 for intratesticular testosterone to AGD (one observation). These values describe individual cases and cannot establish predictive performance for either KER.

For the 48 AR-AGD group means in the primary evaluation, the empirical qKER gave an RMSE of 0.0823 and skill of +0.3779 (95% interval 0.265 to 0.525) relative to no change. The flutamide trajectory gave an RMSE of 0.0866 and skill of +0.3455 (0.144 to 0.490). Giving the trajectory the higher weight selected by Build cross-validation yielded an RMSE of 0.0819. These small differences do not establish which method would perform best for other chemicals. Across the 51 cases common to both methods, averaging the two predictions gave an RMSE of 0.1277, compared with 0.1266 for the empirical models and 0.1301 for the trajectories.

Six vinclozolin groups shared a control with flutamide. Restoring these groups in a sensitivity analysis expanded the AR antagonism to AGD evaluation to 54 cases from 19 datasets. RMSE was then 0.0814, a 41% reduction relative to predicting no change. Excluding the groups left 48 cases from 18 datasets and a 38% reduction. Both estimates depended largely on vinclozolin.

At a cutoff of 0.95 of control, the trajectory predictions for the 50 cases had a sensitivity of 0.667 and a specificity of 0.800. The trajectories classified 76% of responses correctly, compared with 70% for predicting no effect in every case. The area under the receiver operating characteristic curve was 0.785 for the trajectory, 0.821 for the upstream response, and 0.834 for exposure. These measures describe classification of individual group responses across three KERs. They cannot establish how well the empirical AR-AGD model classifies chemicals.

For dexamethasone, the observed AGD index was 1.001. The fixed-curve analysis predicted 0.916 from the DBP trajectory (Event 2298 to Event 1688). For circulating testosterone, the DEHP trajectory predicted 0.980 (Event 2298 to Event 1690), compared with an observed mean of 0.491 from two measurements at the matched exposure. For AGD, the DEHP trajectory predicted 1.014 and the pooled Build trajectory 0.928. The upstream response of 1.007 exceeded the ranges of both individual AGD trajectories, so the estimates used their nearest endpoints. These comparisons are diagnostic. Both the pooled score and the 51-case comparison counted the AGD case once, using the DBP estimate.

##### *Vinclozolin benchmark concentrations*

Among the held-out substances, only vinclozolin had enough AGD measurements to fit an in vivo curve for comparison with the assay-based estimates. For each target reduction in AGD, we combined the in vitro AR curve with the empirical qKER for AR antagonism to AGD (Event 26 to Event 1688) to estimate the nominal assay concentration. The animal data yielded a separate estimate of modeled peak maternal plasma concentration (Cmax) for the same reduction. Comparing the two estimates assumes that nominal assay concentrations and modeled internal concentrations are comparable. Table S5 lists the benchmark exposures for the individual curves. Prediction errors were assessed against measured AGD for held-out substances (Figure 6).

**Table S5.** Dose-response potency and benchmark exposure estimates by substance and key event.

| Substance | KE | Axis | EC10 | EC50 | BMD5 | BMD10 | EC50 95% CI |
| --- | --- | --- | --- | --- | --- | --- | --- |
| Flutamide (B) | 26 | conc | 0.001583 | 0.03898 | not reached | 0.0002412 | 0.0078-0.2616 |
| Cyprodinil (B) | 2468 | conc | 0.1597 * | 0.8903 | not reached | not reached | no, a single dataset |
| DBP (B) | 2298 | dose | 13.12 | 650.9 | 46.3 | 66.51 | 44.91-1160 |
| DEHP (B) | 2298 | Cmax | 6.248 | 10.77 | 4.234 | 6.256 | 7.736-40.53 |
| DEHP (B) | 1690 | Cmax | 10.81 | 14.23 | 11.76 | 12.71 | 0.0172-62.92 |
| DBP (B) | 1688 | dose | 977.2 * | 7151 * | not reached | 231.8 | 3.106-7.596e4 |
| DEHP (B) | 1688 | Cmax | 16.46 | 3515 * | 3.586 | 14.39 | 6.976-3515 |
| Flutamide (B) | 1688 | Cmax | 0.05104 | 0.5869 | 0.03243 | 0.108 | 0.0672-11.23 |
| Fenitrothion (E) | 26 | conc | 0.02148 | 4.049 | 0.01533 | 0.0412 | 0.2221-17.63 |
| Vinclozolin (E) | 26 | conc | 0.01669 | 0.1698 | 0.01299 | 0.0259 | 0.1050-0.3202 |
| Dexamethasone (E) | 2468 | conc | 0.8514 | 1.121 | not reached | not reached | 0.0004-1.182 |
| Vinclozolin (E) | 1688 | Cmax | 0.6219 | 1.325 | 0.7015 | 1.012 | 0.6185-2.875 |

*Note.* ECx refers to the fitted response span. BMD5 and BMD10 correspond to 0.95 and 0.90 of control. Benchmarks are concentrations for conc (assay) and Cmax (modeled plasma peak), both in mg/L. For flutamide, assay values are potency-adjusted concentrations in mg/L of flutamide. Dose is in mg/kg body weight/day. “Not reached” means the response was already below the target at the lowest tested exposure. An asterisk marks extrapolation.

For vinclozolin, the estimated nominal assay concentrations for 5% and 10% reductions in the AGD index were 0.541 and 1.1997 mg/L, respectively. Both fell within the tested assay range and gave AR responses within the fitted qKER range. The animal data yielded peak maternal plasma concentrations of 0.7015 and 1.0116 mg/L for the same reductions, both within the modeled maternal range of 0.0231 to 10.8 mg/L. Neither set of concentrations provides an administered-dose point of departure without a conversion appropriate to the exposure route and developmental stage. Omitting one Build publication at a time in a separate check left only eight of 14 pairs within range. A threshold-linear fit ranked just ahead of the power fit (RMSE 0.0745 versus 0.0762) and gave a nominal assay concentration of 0.601 mg/L for a 10% reduction. We retained the primary equation.

##### *Residual differences between groups of studies*

Pooling data across substances and studies assumes that normalization makes the responses comparable. Two KERs ending at AGD had enough data to examine this assumption. We averaged the residuals within each dataset to limit the influence of larger studies. For each of six factors, we divided the spread of these averages across factor levels by the residual standard deviation. Grouping by substance gave a ratio of 0.33 for intratesticular testosterone to AGD and 1.36 for circulating testosterone to AGD. Grouping by the AGD basis recorded for each measurement (Section 3.4) gave ratios of 0.52 and 0.53, both borderline by the criteria in Table S9. The ratio for route of administration was 0.97 for Event 2298 to Event 1688. Only three datasets fell in the smaller group, so we could not distinguish the effect of route from differences among studies. Across both KERs, the ratios were 0.26-0.32 for coverage of the masculinization programming window and 0.24-0.34 for dosing beyond birth. These small residual differences describe the two pooled Build fits. Whether pooling exposure windows improves prediction remains unknown.

##### *Effects of record selection on evaluation*

Without the percent-change records, the fitted AR curve no longer covered the exposures needed to evaluate fenitrothion. The fixed-curve evaluation then covered 47 cases across 2 held-out substances instead of 50 across 3. Skill fell from 0.257 to 0.234, reflecting changes in both records and substances. Removing the seven DBP records left the score unchanged. Those records supported a KE outside the only KER with enough cases for separate evaluation. These checks offer limited evidence on prediction for new substances.

Restoring the percent-change records extended the Event 26 curve to cover the exposures at which AGD was measured for fenitrothion. Despite this overlap, the modular trajectory performed worse than predicting no change. The 3 AGD measurements averaged 1.065 of control, indicating no shortening, whereas the mean trajectory prediction was 0.978. Skill was −0.318 for fenitrothion and 0.362 for vinclozolin on the same KER. Fenitrothion showed activity at the initiating event over five orders of magnitude in concentration, with AR activity falling to 10 percent of control at the upper end. At the doses tested, however, there was no measurable change in the adverse outcome. A screen based on this KER could therefore predict shorter AGD where none was observed.

##### *Differences between empirical qKER and trajectory estimates*

For AR antagonism to AGD (Event 26 to Event 1688), 119 records contributed to the two dose-response curves underlying the modular trajectory, whereas the empirical qKER used 14 paired observations. Even when applied to a new chemical, the trajectory depends on the downstream curve of the reference substance. The empirical qKER uses the paired, normalized measurements to estimate the downstream response directly from the upstream response.

On the paired Build observations, the modular trajectory gave a lower RMSE for three of the four KERs fitted by both methods. The empirical qKER gave a lower RMSE for the fourth. Each trajectory drew on eight parameters from its two source curves, whereas each empirical equation used two. The advantage of the trajectories in Build did not extend to the 51 common held-out cases. A close fit for the reference substance reflects how well the two source curves describe that substance (Conolly et al., 2017; Perkins et al., 2019). Assessing transfer requires measurements from chemicals held out of model fitting.

Resampling whole datasets gave intervals for 11 of the 12 source curves. The EC50 intervals spanned 3.1-fold to about 24,500-fold. The widest intervals included fits in which fitted midpoints fell beyond the tested range or slopes reached a parameter bound. For AR antagonism to AGD, the estimated modular slopes were 0.27 for flutamide (0.085 to 1.395) and 0.42 for vinclozolin (0.25 to 0.62). The overlapping intervals leave the difference between substances unresolved.

For the KER linking intratesticular testosterone to AGD, the only dexamethasone group had an AGD response close to control (1.001). The absolute errors at the nearest endpoints were 0.0845 for the DBP trajectory and 0.0128 for the DEHP trajectory. One observation outside both trajectories’ ranges cannot establish which reference substance would predict better. We therefore report the errors without assigning a separate skill score to either trajectory. The empirical qKER requires no reference trajectory.

##### *Chemical coverage and limits of the evaluation*

Only one KER allowed a test of transfer between two Build substances. Among the held-out substances, only the AR-AGD qKER had sufficient observations for a separate evaluation. The other two KERs in the pooled trajectory analysis each relied on dexamethasone alone. They linked intratesticular testosterone to circulating testosterone (Event 2298 to Event 1690) and to AGD (Event 2298 to Event 1688). No Build trajectory was available for cellular testosterone and AGD (Event 2468 to Event 1688), and no held-out pairs met the evaluation criteria for circulating testosterone and AGD (Event 1690 to Event 1688). The section “Prediction errors and evaluation samples” explains how the dexamethasone measurements contributed to each comparison.

The AR antagonism to AGD qKER reduced error for the held-out observations, but only two substances were available to assess transfer. Gray et al. (2020) pooled more than 250 studies on about 60 potentially antiandrogenic chemicals to assess how well in vitro potency predicted the dose during gestation associated with shorter AGD. In vitro potency explained less than six percent of the variation, whereas a short-term in vivo assay in castrated adult rats explained about 85 percent. For example, bisphenol C was as potent as hydroxyflutamide in vitro but caused no reproductive malformations in utero. Pyrifluquinazon was about 380-fold weaker in vitro yet shortened AGD and caused malformations at every dose tested (Gray et al., 2019). Our test of transfer within Build covered two substances and a separate in vivo KER. These findings suggest testing whether an intermediate in vivo measurement improves prediction of AGD from receptor antagonism.

Prediction requires evidence that the chemical acts through the AOP in question. The batch tool leaves the prediction blank if the concentration falls outside the tested assay range or the response falls outside the fitted qKER range. For dexamethasone, the lack of a usable AR curve prevented an AR-AGD prediction. A missing prediction does not indicate absence of an effect.

##### *Gaps in paired measurements*

Even when a study reports both KEs for the same substance, the exposure ranges may overlap only partly. Pairing the responses by interpolation requires an informative upstream curve within that overlap. Extending the comparison beyond it would require extrapolation.

The eligible records covered four species, including the species of origin of cell lines, 21 in vitro model labels, seven endpoint definitions, and four study designs spanning in vitro, in vivo, and two ex vivo preparations. We grouped the eight ways of adjusting AGD for body size into two categories. Individual curves drew on one to twenty-three datasets, yet paired measurements were scarce. Each record represented a group mean, with a median of four experimental units per group. Both KEs shared an exposure in 24 Build combinations of substance, KER, and exposure. Nine included a match on source, species, strain, route, dose, schedule, and age. Borch et al. (2006) reported intratesticular and circulating testosterone by DEHP dose group. No records linked both responses to individual animals.

The 29 borderline Build records remained in the analysis, with exposure timing recorded relative to the masculinization programming window. Alternative timing rules allowed us to examine how the fitted Build curves depended on these choices. Residuals from the pooled Build fits describe differences among timing groups. The analysis did not compare the predictive performance of pooled and separate fits.

When both KEs are measured in vivo, multiplying both exposure scales by the same constant leaves the modular trajectory unchanged. Conversion from administered dose to estimated maternal plasma concentration can change the trajectory if the conversion varies by dose or species. For DEHP, the conversion was nonlinear and differed by species. The three in vivo slopes changed by 0.6, 16, and 21 percent, each remaining within its resampling interval. When the upstream KE is measured in vitro, the assay concentration and administered dose represent different quantities. Comparing them requires a toxicokinetic conversion that can affect the fitted KER.

The choice of chemicals further limits evaluation. In this dataset, receptor antagonists had in vitro antagonism and AGD records but no testosterone records. Substances acting on steroidogenesis had testosterone and AGD records but no in vitro antagonism records. This pattern reflects both the assays selected and the biological responses. For instance, neither vinclozolin nor flutamide altered fetal testicular testosterone production in ex vivo tests. During sexual differentiation, testosterone production is constitutive and independent of luteinizing hormone, so receptor blockade does not feed back on synthesis (Gray et al., 2021). Each substance can test only the KERs relevant to its action, and selecting a diverse set of chemicals can still leave some AOPs untested. Linuron and prochloraz both antagonize AR in vitro and reduce fetal testosterone production, with a reduction of about forty percent for prochloraz (Gray et al., 2021). Measurements of the initiating event, the testosterone KEs, and AGD at comparable exposures for either chemical could provide an independent test of the testosterone-mediated branch.

##### *Study design simulations*

The simulations used 10 exposure levels and a residual standard deviation of 0.177 relative to control, both based on the fitted Build curves. With two records per level, mean skill exceeded zero in 28% to 52% of scored repetitions. The benefit of adding substances depended on how much their KER slopes varied. At a log-scale standard deviation of 0.15, increasing the number of substances from two to six raised the proportion of successful repetitions from 38% to 47%. At 0.30, the proportion fell from 35% to 28%. For three substances at 0.15, increasing replication from two to nine records per level raised the proportion from 52% to 98%. The smallest design that met the criterion at 0.15 used two substances and six records per level. At 0.30, the two smallest successful designs required the same total number of observations. Four substances with nine records per level gave positive mean skill in 80% of repetitions and six substances with six records per level in 85%. In the fixed-budget simulation, no allocation met the criterion at 16 or 24 observations per event and substance. With 48 observations, all four allocations met it at 0.15 and none at 0.30.

For a cross-layer KER linking an assay to an animal endpoint, additional in vitro measurements can reduce uncertainty in the upstream dose-response curve. Receptor and steroidogenesis assays can cover a wider concentration range at lower cost than animal studies. They can also reveal activity in chemicals that do not cause the adverse outcome. Such chemicals are essential for estimating specificity. AGD, by contrast, reflects androgen action over a three-day developmental window and still requires measurement in an animal. Before planning further in vivo work, researchers could look for measurements in completed studies, particularly those that recorded several events in the same experiment.

##### *Data extraction and traceability*

Two linked worksheets hold the study details and measurements, with one record per dose or concentration group. The source table gives record and dataset identifiers, the source location, the selection decision, and, where available, the original publication for each of the 710 records. Eligibility required a positive exposure, a response that could be expressed on the common scale, and no exclusion flag from the initial screening. We excluded groups flagged for overt general toxicity or *in vitro* cytotoxicity because these effects could complicate attribution of the response to the KE. Zero-dose controls remained in the table as the basis for normalization but could not enter fits on a log exposure scale. We also excluded six vinclozolin groups sharing a flutamide control and two probable DBP duplicates. Table 1 gives the counts at each stage. Supplementary Methods S1 describes the search, screening, and extraction procedures.

##### *Harmonization of exposures and responses*

Converting both in vitro concentrations and modeled internal concentrations to mg/L put them in the same units. Administered doses were expressed in mg/kg body weight/day. To compare responses across laboratories and assays, we expressed each response relative to its concurrent study control. Lower values on this scale indicate a larger decrease in the measured response.

AGD also varies with body size, and studies reported it on at least four incompatible scales. The common measure here was the anogenital index, defined as AGD divided by the cube root of body weight. Some studies reported the index directly. For the others, we calculated it from the reported AGD and body weight. Section 3.4 compares the two groups.

##### *Evaluation with different types of paired data*

A separate estimate of predictive performance for a KER required at least three cases. A single eligible pair could still contribute to a pooled comparison. Most comparisons with measured outcomes used a fitted upstream curve to estimate the response at the exposure tested in the downstream study. Supplementary Methods S6 describes the other types of pairs and the criteria for including them.

Skill is the proportional reduction in root-mean-square error (RMSE) relative to a reference prediction, calculated as $1 - \text{RMSE}/\text{RMSE(reference)}$. One reference assumed no change from control. The other used the mean of the observed responses in the comparison. For pooled analyses, this was a single mean across all cases. For a comparison within one substance, it was the mean for that substance alone. This reference is retrospective because it requires observed outcomes. Skill was undefined when the reference error was zero. Intervals for the fixed-curve comparisons came from 4,000 bootstrap resamples of datasets or exposure-matched pairs. For classification, we tested cutoffs of 0.85, 0.90, and 0.95 of control (Figure S3 shows 0.95). The reference accuracy was the proportion correctly classified by assigning every record to the most frequent class. We also compared how well the KER prediction, the upstream response, and exposure alone ranked the same observations. Rescaling a predictor leaves this comparison unchanged if it preserves the order of the cases.

##### *Sources of uncertainty*

Much of the uncertainty, particularly for the adverse outcome, arose from sampling and from decisions about how to handle the data. Resampling measured the precision of the estimates given the available observations. Refitting the models under alternative data-handling choices showed how much the estimates depended on those decisions. Giving more weight to measurements with greater reported precision had less effect.

The intervals for different sources of uncertainty have distinct interpretations. Records from one dataset can share animals, controls, and study procedures. To preserve these dependencies, we drew whole datasets with replacement and refitted each curve in 800 bootstrap resamples. The 2.5th and 97.5th percentiles gave the limits of each parameter interval. For curves based on a single dataset, variation within that study gives no measure of differences between studies, so we report no interval. In the modular analysis, uncertainty in the fitted curves carries through to the trajectory and its predictions. For the empirical AR-AGD model with the curves held fixed, the interval describes variation among Evaluation datasets.

##### *Transfer between Build substances*

Testing whether a trajectory fitted to one Build substance applies to another requires fitted curves for both KEs in both substances. Only one of the four KERs with a trajectory met this requirement (Figure S1). The $R^2$ shown for each trajectory is the lower of the two source-curve values. Compared with predicting no change, skill was 0.750 when the DEHP trajectory predicted the DBP response and 0.655 in the reverse direction. With the mean fitted downstream response of each held-out substance over the shared upstream range as the reference, skill fell to −0.22 for DBP and −2.59 for DEHP. The 95 Build AGD observations ranged from 0.52 to 1.10 of control, with most within 0.10 of control. Both trajectories improved on a prediction of no change, but neither improved on the mean of the fitted target response.

##### *Sensitivity to exposure assumptions*

Three of the 51 eligible dosed DBP records lacked estimates of internal exposure, so all DBP records retained administered dose as the exposure measure. The flutamide model used fenitrothion as a proxy for the pregnancy component and predicted plasma concentrations of the parent compound. The simulated route was not specified. In the primary analysis, we matched total maternal plasma Cmax to the potency-adjusted assay concentration for flutamide and to nominal assay concentrations for other substances. We did not adjust for the unbound fraction. To assess how exposure assumptions affected the results, we omitted the 20.7 potency adjustment in one analysis and substituted fetal for maternal peak concentrations throughout a second analysis. Each analysis repeated the pairing of responses and the selection of equations using Build data alone.

Each qKER drew on one to 34 datasets from one or two Build substances. Three held-out substances contributed to each of the broader evaluations, which comprised 50 cases with the curves held fixed, 51 cases common to both methods, and 52 cases in the direct empirical evaluation. The 48-case evaluation used the fitted upstream response for two substances and covered only Event 26 to Event 1688. All fitting pairs for this KER came from flutamide, leaving uncertainty about transfer to other chemical classes. For Event 2468 to Event 1688, there were insufficient Build datasets for cross-validation. For Event 1690 to Event 1688, the RMSE in Build cross-validation was 0.0850, compared with 0.0856 for the training-mean reference in the same folds. No held-out pairs were available for this last qKER, so its use is limited to exploratory calculations within the fitted upstream range. For DBP, circulating testosterone measured at 500 mg/kg/day in three groups of mice carrying human or rat fetal testis xenografts supplied three downstream observations for Event 2298 to Event 1690. Their mean also supplied the upstream response for 11 rat AGD observations. Excluding the host data left DEHP alone. For Event 2298 to Event 1690, the power coefficient and exponent changed from 4.012 and 5.220 to 2.040 and 3.643 (15 pairs). The predicted response for both dexamethasone groups fell from 0.977 to 0.945, still above the observed 0.393 and 0.588. For Event 1690 to Event 1688, both coefficients were unchanged to four decimal places. The lower cross-validation RMSE of 0.0644 applies only to the remaining 47 pairs.

Without the potency adjustment, 40 of the original 48 cases could be scored. Refitting with fetal concentrations left 34. The 34 cases common to both checks and the primary model all came from vinclozolin groups with AGD indices between 0.933 and 1.065 of control. For these groups, RMSE was 0.0385 for the primary model and 0.0366 for a prediction of no change. It rose to 0.1809 without the potency adjustment and 0.1837 after refitting with fetal concentrations. Predictions were sensitive to the exposure assumptions even in this subset, which excluded all large reductions in AGD. The comparison cannot establish which plasma concentration best represents fetal tissue exposure. We retained the primary equation after both post hoc checks.

##### *Evidence for pooling by study factor*

Each AGD record used for modeling identifies the anogenital index as reported or calculated. In the two pooled Build fits, average residuals by dataset differed little between groups defined by MPW coverage or by whether dosing continued after birth (Table S9). For the KER linking circulating testosterone to AGD, the species comparison was borderline, with only three datasets in the smaller group. Differences associated with substance identity and administration route varied between the two KERs. The comparison of in vitro dose-response curves covered two mammalian assay classes for a single substance. More observations would be needed to extend these findings to other studies.

For DEHP, lowering the upper bound for EC50 from 100 to 10 times the highest tested concentration reduced the contrast between calculated and published indices from 393-fold to 39-fold. Despite this large change in estimated potency, the RMSE of the pooled curve changed only from 0.04316 to 0.04332.

##### *Coverage of events and exposure levels*

The distribution of records across KEs and exposure levels mattered more for curve fitting than the total number of records. A four-parameter curve required at least four distinct nonzero exposures. Only 12 of the 18 substance-by-event combinations with usable records met this minimum. Coverage ranged from 3 of 3 for AR antagonism and 2 of 2 for reduced cellular testosterone to 2 of 3 for reduced intratesticular testosterone, 1 of 3 for reduced circulating testosterone, and 4 of 7 for reduced AGD. Two or three dose groups may suffice to detect an effect, the purpose of most of the in vivo studies used here (OECD, 2008). Even a study that detects an effect may therefore lack enough exposure levels to fit a curve. Further screening of its records cannot supply the missing exposures.

##### *Derivation of the modular trajectory*

A modular trajectory starts with two dose-response curves fitted for the same substance, one for each KE (Figure 4). At exposure x, the upstream response is $u(x) = b_u + (t_u - b_u) / (1 + (x / e_u)^{h_u})$, with a corresponding curve $d(x)$ for the downstream response. Evaluating both curves at 300 logarithmically spaced exposures within their shared range gives the pairs $(u(x), d(x))$ that trace the modular trajectory. Exposure determines the pairing, and the trajectory describes how one response varies with the other. We summarized the trajectory by fitting a linear equation, $d = a + s \cdot u$, and a Hill equation based on the upstream decrease from control (Supplementary Methods S6).

##### *Inputs and outputs of the two methods*

Table S6 compares the inputs and outputs of the two methods for fitting a qKER and shows how an in vitro curve can provide a benchmark exposure. For a reference substance, the trajectory pairs the upstream and downstream predictions at each exposure in the range shared by both curves. Predictions for another chemical still depend on the downstream curve of the reference substance.

**Table S6.** Inputs and outputs for modular and empirical qKER fitting and benchmark exposure estimation.

| Method or application | Input required | Output | Conditions for use |
| --- | --- | --- | --- |
| Trajectory | A fitted dose-response curve for each key event in a reference substance | Paired upstream and downstream responses predicted from the reference curves | The substance of interest is the anchor, or is known to behave like it |
| Fitted response-response model | Paired observations of the two responses, from any Build substances | A fitted KER with 2 parameters and a defined range of upstream responses | A comparable upstream response within the fitted range is required. Table S4 specifies the evidence and use limits for each KER. Event 1690 to Event 1688 is exploratory only. |
| Estimate a benchmark exposure | An empirical qKER eligible for benchmark calculation and the substance's own upstream exposure-response curve | Downstream responses within the supported range. An eligible link can give the exposure for a specified response. | The in vitro benchmark example uses Event 26 to Event 1688. The exploratory Event 1690 to Event 1688 link gives no benchmark exposure. |

The empirical qKER relates the downstream response directly to the upstream response using pairs of normalized values that can come from different Build substances. We compared six candidate equations with two reference models that assume no KER. Five equations predict a downstream response of 1 when the upstream response is 1. The unrestricted linear model leaves that response free to vary. For circulating testosterone to AGD (Event 1690 to Event 1688), the comparison was between the power and threshold-linear equations. Both predict no AGD shortening through this KER when circulating testosterone is at or above its control value. Observations from the same downstream dataset can share animals or a control, so each refit omitted a whole dataset in turn. Prediction errors for the omitted datasets guided the choice among equations whose fitted parameters stayed away from the preset bounds.

##### *Response adjustments and exposure windows*

Three adjustments to the response and exposure scales affected 130 of the 710 source records before selection. For male AGD indices originally standardized using male and female control values, we used the reference ratio described in Supplementary Methods S2. We also adjusted nominal flutamide concentrations for relative potency in the AR assay. For responses originally normalized to a dosed group, we recalculated the values relative to the corresponding zero-dose control. Separate columns preserve the original value, correction, and factor for each affected record.

We compared each exposure schedule with the species-specific gestational window described in Supplementary Methods S2 (Welsh et al., 2008). All eligible records remained in the primary analysis. The section “Assay comparability and exposure timing” reports the sensitivity analysis in Build. The mixed-effects tests addressed timing separately, using gestation days 15.5 to 18.5 for both species (Supplementary Methods S4).

##### *Weighting and record selection*

Each record contributed equally to the primary fits, although most records represented group means that varied in precision. To examine the effect of these differences, we repeated the fits with weights equal to the inverse square of each standard error. Each standard error required the same conversion to the normalized scale as the corresponding response. Usable standard errors were available for 440 of 561 records. For the remaining 121, the estimates were based on the median coefficient of variation for the same KE. Supplementary Methods S5 describes the weighting procedure and the treatment of missing measures of variation.

The primary analysis included 89 high-throughput records expressed as percent change from control and seven DBP intratesticular testosterone records with a blank control cell in the transcription. Earlier analyses had omitted both groups. To assess their influence, we removed each group in turn from the normalized data, refitted the curves, reconstructed the trajectories, and repeated the held-out evaluation. Records for dose groups excluded during screening for overt general toxicity were unavailable, so we could not test the effect of reinstating them.

##### *Data needed to evaluate screening performance*

An estimate of screening specificity requires chemicals that do not cause the adverse outcome. Studies of known antiandrogens provide few such examples. Cyprodinil showed strong upstream activity with little change in AGD, but the studies covered too few exposure levels to fit an AGD curve. A targeted search for studies reporting no adverse effect could help identify additional examples. Table S7 summarizes the evidence for each data requirement.

**Table S7.** Study design considerations and the evidence from measured responses and simulations.

| Study design consideration | Suggested approach | Evidence in this work |
| --- | --- | --- |
| Records per dose level | Include enough observations to estimate the response and its variability. | With two records per dose level, mean skill exceeded zero in 28% to 52% of scored repetitions. With four, the range was 53% to 100%. The required replication depended on the simulated conditions. |
| Distinct non-zero exposure levels per KE | Use at least four levels spanning the response for a four-parameter curve. | Three of the seven substances had fewer than four distinct positive exposures for AGD. |
| Response size at both ends of a KER | Choose exposures that span the response range. | Cyprodinil reached a 7% reduction in AGD, and dexamethasone and fenitrothion showed no reduction. Each had too few exposure levels to fit an AGD curve. |
| Chemicals carrying each KER | Use several substances for fitting and reserve others for testing. | Two empirical qKERs used one Build substance and three used two. Only one KER had modular trajectories from two Build substances. |
| Chemicals in the evaluation set per KER | Include more independent test chemicals. | Vinclozolin supplied 45 of 48 AR to AGD cases and 45 of 50 cases in the pooled trajectory evaluation. |
| Chemicals with no observed AGD decrease | Include chemicals that do not shorten AGD. | Estimating specificity at the chemical level requires independent substances with no AGD decrease. |
| Both KEs in the same study | at least one per KER | None of the 161 paired observations links both responses in an identified animal. Borch et al. (2006) paired two testosterone responses by dose group. |
| Body weight reported with AGD | When reporting raw AGD | Without body weight we cannot calculate the index from a raw distance. We retained published indices even when body weight was unavailable. |
| Covariates recorded per measurement | species, strain, basis, endpoint, assay, window | For DEHP, the 393-fold EC50 difference depended on a fitting limit. |
| Toxicokinetic model | for cross-layer KERs first | Changing the exposure scale shifted the three in vivo slopes by 0.6% to 21% and the cross-layer slope by a factor of four. |
| Reference predictions | Report error against simple reference predictions. | We compared AR to AGD prediction errors with those for no change from control and for the pooled observed mean. |

Of the 561 eligible records, 508 reported both a standard deviation and a standard error. The median group size in these records was 3.5, with an interquartile range of three to seven. The studies therefore already included some of the replication examined in the simulation. Equal weighting ignores differences in group size and dispersion. Accounting for the precision of each group mean requires no additional animals and can help identify where more measurements are needed. Weighting alone cannot provide a fourth exposure level when a study tested only three.

##### *Steps in model development*

Figure 1 follows the data from screening (Section 2.2) through harmonization (Section 2.3) and estimation of internal concentrations where possible (Section 2.4). Mixed-effects models assessed sources of variation and study factors (Section 2.5). After fitting dose-response curves for eligible groups (Section 2.6), we used paired responses to fit empirical qKERs and tested them where held-out data allowed (Section 2.7). Supplementary Methods S6 and S7 describe the trajectory comparison and study design simulation.

##### *Comparison of the three mixed-effects analyses*

With the original normalized responses in the third analysis, the likelihood ratio for exposure window was 1.51 ($p = 0.219$). The estimated difference associated with MPW coverage was −0.045 (interval −0.118 to +0.027). The test of AGD basis gave $p = 0.143$ on the harmonized scale and $p = 0.508$ on the original scales. Replacing only the 94 calculated indices with distances gave $p = 0.264$ for the exposure window. With species-specific windows and harmonized indices, the coefficient was −0.053 (95% interval −0.121 to +0.016, likelihood-ratio $p = 0.128$). These tests do not establish that the windows or response measures are equivalent. With the mixed-coverage study held fixed, the permutation p-value was 0.212. Retaining the Wolf entries instead of the Gray entries gave a similar estimate for the common window (−0.040, likelihood-ratio $p = 0.165$). Both affected qKERs retained the same equation forms. Build cross-validation RMSE changed from 0.0583 to 0.0581 for intratesticular testosterone to AGD and from 0.0850 to 0.0855 for circulating testosterone to AGD.

**Table S8.** Mixed-effects comparisons of study design factors on the harmonized AGD scale.

| Factor | Variance absorbed (%) | ΔBIC | Spread | Smallest level (n) | Thin |
| --- | --- | --- | --- | --- | --- |
| route of administration | 12.0 | +5.5 | 0.138 | 9 | yes |
| species | 1.1 | +3.8 | 0.044 | 10 | yes |
| the normalization basis | -1.1 | +2.8 | 0.032 | 50 | |
| the exposure window | -2.7 | +2.7 | 0.043 | 20 | |
| age at measurement | -12.5 | +7.5 | 0.141 | 7 | yes |

*Note.* Variance absorbed is the percentage decrease in total estimated variance across substances, between studies and within studies when a factor is added to the dose-only model. A negative value indicates an increase. Spread is the largest fitted difference between factor levels as a fraction of the control response. Negative ΔBIC favors including the factor. Thin indicates fewer than 20 records in the smallest group.

##### *Reported and calculated anogenital indices*

The 76 exclusions among 220 AGD records comprised 68 controls, six groups sharing a control with a Build substance, and two probable DBP duplicates. Of the 144 eligible indices, 94 were calculated from AGD and body weight and 50 came from the publications. No study allowed a direct comparison of both types for the same chemical. For DEHP, the estimated EC50 was 8.94 mg/L with published indices and 3,515 mg/L with calculated indices. The latter reached the fitting limit. Raw AGD varies with growth, but the contrast also reflects study differences and the fitting constraint.

##### *Reference predictions in the pooled evaluation*

For the 50 cases in the pooled trajectory evaluation, RMSE was 0.1101 for the trajectories, 0.1482 for no change, and 0.1344 for the pooled mean of all 50 responses. With the curves held fixed, skill was +0.257 (95% interval +0.068 to +0.438) relative to no change and +0.181 (−0.001 to +0.350) relative to the pooled mean. The intervals came from resampling 20 groups, comprising 18 downstream datasets and two exposure-matched dexamethasone groups. Only the interval for the comparison with no change excluded zero. When we also accounted for uncertainty in the fitted curves, both intervals included zero (Figure S3). Vinclozolin contributed 45 of the 50 cases, limiting conclusions about performance across chemicals.

##### *Effect of the exposure scale on trajectory slopes*

Multiplying both dose axes by the same constant should preserve the trajectory slope. For DBP, the largest absolute change from the original slope of 0.194657 was 0.000226 after refitting the curves at each of 5 scales. For DEHP, conversion depended on dose and species. Substituting modeled concentrations for administered doses changed the three in vivo slopes by 0.6, 16, and 21 percent, all within their resampling intervals. Concentration per unit dose rose 93-fold across the tested range. At 500 mg/kg, the model gave 20.8 mg/L in rats and 1.18 mg/L in mice. Distinguishing the two species at this dose added an exposure level to the DEHP curve for AGD (Event 1688) and improved the fit to $R^2 = 0.69$. For DBP, incomplete model coverage meant retaining administered dose, which mainly affected potency comparisons. The one cross-layer KER depended on converting the in vivo exposure alone. The flutamide slope for Event 26 to Event 1688 rose from 0.07 to 0.27 after conversion despite similar upstream response ranges (0.14 to 0.92 after conversion and 0.14 to 0.90 before).

The empirical qKER uses paired Build responses directly, whereas the trajectory depends on two curves for a reference substance. We compared their predictions on the same held-out observations.

##### *Predictive performance on common observations*

Each retrospective comparison used the pooled mean of the observations included in that comparison. For the 48 AR-AGD group means, the empirical qKER gave a skill of +0.3171 relative to this mean. Across the 51 cases common to both methods, skill was +0.1448 for the empirical qKERs and +0.1211 for the trajectories. Including the additional diagnostic case gave a skill of +0.1468 for the 52 empirical cases. In the 50-case trajectory analysis, the interval for mean signed error included zero whether or not we accounted for uncertainty in the fitted curves. At a cutoff of 0.95 of control, the area under the receiver operating characteristic curve was 0.785 for trajectories, 0.821 for upstream response, and 0.834 for exposure alone. Trajectories ranked the 50 cases less accurately than either comparator at all three thresholds. Vinclozolin supplied 45 of these cases. Neither this comparison nor the evaluation of the AR-AGD qKER in two substances establishes screening performance across chemicals.

##### *Comparison of testosterone and AR responses*

Across the four Build trajectories ending at AGD, the flutamide slope for AR antagonism was 0.27, compared with 0.19 to 0.26 for the three testosterone trajectories. All intervals included 0.14 to 0.33, leaving the difference between routes unresolved. Receptor antagonists may shorten AGD more than inhibitors of androgen synthesis because residual androgen can still activate the receptor when synthesis falls (Svingen, 2026). Only the flutamide trajectory linked an in vitro assay to an animal measurement. Its slope depended on a toxicokinetic conversion that used fenitrothion as a proxy for the pregnancy component of the flutamide model. Paired measurements over overlapping exposure ranges for more antagonists would help distinguish biological differences from the effects of dose conversion.

##### *Reporting and within-study measurements*

None of the 161 pairs came from the same identified animal. Measuring testosterone and AGD in the same litters where feasible, alongside body weight, would give a more direct test of the KER. Assessing the precision of each mean requires the group size, dispersion, and experimental unit (litter or pup). Comparisons across studies also depend on species, strain, exposure window, assay system, endpoint definition, and adjustment for body size.

**Table S9.** Evidence on data pooling by study factor and level of analysis.

| Factor | Level | Verdict | Deciding evidence | Support |
| --- | --- | --- | --- | --- |
| Control-normalized distance versus control-normalized index | record | do not pool | Body weight affects distance. Timing tests do not establish that the scales are equivalent. | Same 144 AGD records |
| AGD normalization basis | KER | borderline | spread / residual SD 0.52 and 0.53 | 34 and 32 datasets (smallest groups 15 and 15) |
| age at measurement | record | Provisionally pooled. Age differences need further study. | Likelihood ratio 7.45 on 3 df, $p = 0.059$ | 144 records, smallest level 7 |
| Four data-handling choices | curve | Unresolved. Included in the uncertainty analysis. | Median EC50 span was 4.6-fold. The 393-fold DEHP span depended on a fitting limit. | 10 curves with alternative fits |
| dosing extends past birth | KER | Small residual differences | spread / residual SD 0.24 and 0.34 | 34 and 32 datasets (smallest groups 17 and 15) |
| exposure window covers the MPW | record | Avoid routine pooling across windows. | Likelihood ratio 2.26 on 1 df, $p = 0.133$. Permutation $p = 0.397$ | 144 records, 124 full and 20 incomplete |
| exposure window covers the MPW | KER | Small residual differences | spread / residual SD 0.32 and 0.26 | 34 and 32 datasets (smallest groups 5 and 5) |
| in vitro assay system (yeast against mammalian) | record | Not testable | Yeast assays were excluded before the source table was assembled. | 308 mammalian assay records |
| Assay labels starting with CHO versus other mammalian labels | record | Pooled provisionally for vinclozolin | EC50 of 0.160 versus 0.171 mg/L. The ratio of 0.94 compares assay labels, not species. | 41 versus 132 records |
| data source category | record | Not testable | All AGD records had the same source category. | 144 records |
| route of administration | record | Unresolved: too few observations in one group to assess pooling | Likelihood ratio 4.43 on 2 df, $p = 0.109$. Permutation $p = 0.377$ | 144 records, smallest level 9 |
| route of administration | KER | Borderline for one KER. Few datasets. | spread / residual SD 0.97 and 0.14 | 34 and 32 datasets (smallest groups 3 and 3) |
| species (rat or mouse) | record | Pooled provisionally. Few records in the smallest group. | Likelihood ratio 1.14 on 1 df, $p = 0.286$. Permutation $p = 0.279$ | 144 records, smallest level 10 (mouse) |
| species (rat or mouse) | KER | Borderline. Few datasets in the smallest group. | spread / residual SD 0.06 and 0.65 | 34 and 32 datasets (smallest groups 3 and 3) |
| substance identity | KER | conflicting across KERs | spread / residual SD 0.33 and 1.36 | 34 and 32 datasets (smallest groups 13 and 11) |

*Note.* In the KER rows, the first result refers to Event 2298 to Event 1688 and the second to Event 1690 to Event 1688. Residual spread ratios below 0.50 are small, 0.50 to below 1.00 are borderline, and 1.00 or higher are large.

##### *Sensitivity of potency estimates and slopes*

Table S10 shows the effects of individual data-handling choices on fitted dose-response curves and of combinations of choices on KER slopes (Supplementary Methods S8).

**Table S10.** Potency and slope estimates under alternative data-handling choices.

| Quantity | KE or KER | Substance | Set | Variants | Pooled | Min | Max | Fold span |
| --- | --- | --- | --- | --- | --- | --- | --- | --- |
| EC50 | Event 2468 | Cyprodinil | Build | 1 | 0.8903 | 0.8903 | 0.8903 | 1 |
| EC50 | Event 1688 | DBP | Build | 2 | 7151 | 7151 | 1.08e+04 | 1.5 |
| EC50 | Event 2298 | DBP | Build | 5 | 650.9 | 149.3 | 650.9 | 4.4 |
| EC50 | Event 1688 | DEHP | Build | 5 | 3515 | 8.944 | 3515 | 393 |
| EC50 | Event 1690 | DEHP | Build | 2 | 14.23 | 13.95 | 14.23 | 1 |
| EC50 | Event 2298 | DEHP | Build | 3 | 10.77 | 10.36 | 43.21 | 4.2 |
| EC50 | Event 2468 | Dexamethasone | Eval | 5 | 1.121 | 0.2284 | 1.121 | 4.9 |
| EC50 | Event 26 | Fenitrothion | Eval | 1 | 4.049 | 4.049 | 4.049 | 1 |
| EC50 | Event 1688 | Flutamide | Build | 3 | 0.5869 | 0.0831 | 1.359 | 16.4 |
| EC50 | Event 26 | Flutamide | Build | 3 | 0.039 | 0.0209 | 0.0997 | 4.8 |
| EC50 | Event 1688 | Vinclozolin | Eval | 4 | 1.325 | 0.8436 | 7.229 | 8.6 |
| EC50 | Event 26 | Vinclozolin | Eval | 3 | 0.1698 | 0.1265 | 0.1796 | 1.4 |
| Slope | Event 26 to Event 1688 | Flutamide | Build | 8 | 0.271 | 0.2 | 3.44 | 17.2 |
| Slope | Event 26 to Event 1688 | Vinclozolin | Eval | 12 | 0.424 | 0.155 | 0.605 | 3.9 |
| Slope | Event 2298 to Event 1690 | DEHP | Build | 6 | 0.643 | 0.525 | 0.918 | 1.7 |
| Slope | Event 2298 to Event 1688 | DBP | Build | 10 | 0.195 | 0.110 | 0.362 | 3.3 |
| Slope | Event 2298 to Event 1688 | DEHP | Build | 12 | 0.193 | 0.163 | 0.353 | 2.2 |
| Slope | Event 1690 to Event 1688 | DEHP | Build | 8 | 0.257 | 0.249 | 0.316 | 1.3 |

*Note.* The pooled estimate uses the primary set of records. Fold span is the largest estimate divided by the smallest.

**Table S11.** Linear and Hill equations for the modular trajectories fitted to Build substances.

| KER | Substance | Range | Linear form ($R^2$) | Hill form ($R^2$) | Ceiling |
| --- | --- | --- | --- | --- | --- |
| 26 → 1688† | Flutamide | 0.92-0.14 | $d = 0.755 + 0.271 \cdot u$ (0.79) | $d = 1 - 1.500 \cdot \delta^{3.89} / (1.24^{3.89} + \delta^{3.89})$ (0.95) | 0.59 |
| 2298 → 1688 | DBP | 0.84-0.44 | $d = 0.763 + 0.195 \cdot u$ (0.95) | $d = 1 - 1.184 \cdot \delta^{0.67} / (10^{0.67} + \delta^{0.67})$ ‡ (0.92) | 0.19 |
| 2298 → 1688 | DEHP | 0.96-0.33 | $d = 0.800 + 0.193 \cdot u$ (0.78) | $d = 1 - 0.114 \cdot \delta^{2.19} / (0.0959^{2.19} + \delta^{2.19})$ (0.83) | 0.61 |
| 1690 → 1688 | DEHP | 1.03-0.57 | $d = 0.715 + 0.257 \cdot u$ (0.63) | $d = 1 - 0.298 \cdot \delta^{0.12} / (10^{0.12} + \delta^{0.12})$ ‡ (0.67) | 0.46 |
| 2298 → 1690 | DEHP | 0.96-0.33 | $d = 0.421 + 0.643 \cdot u$ (0.91) | $d = 1 - 0.501 \cdot \delta^{8.73} / (0.543^{8.73} + \delta^{8.73})$ (0.96) | 0.46 |

*Note.* The fitted upstream and downstream responses are $u$ and $d$, respectively. The Hill equation uses $\delta = \max(10^{-9}, 1 - u)$. Range gives $u$ from the lowest to the highest shared exposure. Ceiling gives the lower $R^2$ of the two dose-response curves. † indicates toxicokinetic conversion. ‡ marks a Hill fit near a bound on $K$ or $n$.

**Table S12.** Comparison of qKERs fitted to measured downstream responses and trajectories derived from fitted dose-response curves.

| Aspect | qKER fitted to measured downstream responses | Trajectory derived from fitted curves |
| --- | --- | --- |
| **How responses are paired** | Pair a measured downstream response with an upstream response for the same substance at a comparable exposure. The upstream response can be measured or estimated from a fitted curve. | Fit a dose-response curve for each event in the same Build substance. Take the upstream and downstream estimates at the same exposures within the range covered by both curves. |
| **How the model is built** | Fit prespecified candidate equations, such as power or threshold-linear models. Select the equation using Build data and fix it before evaluation. | Trace the downstream response against the upstream response using the paired curve estimates. Linear and Hill equations summarize the relationship. Evaluation uses the trajectory itself. |
| **When it is useful** | There are enough measured outcomes with comparable upstream responses to fit and examine the relationship. | The source studies tested different exposure levels, and each event has a usable dose-response curve over a shared exposure range. |
| **What limits it** | The fit depends on the number and comparability of usable pairs and on the quality of any estimated upstream responses. | The fit depends on both source curves and the comparability of their exposure scales. The 300 calculation points trace the curves. The independent evidence comes from the experiments. |
| **Held-out AR-AGD performance** | RMSE of 0.0823 on the 48 common cases. | RMSE of 0.0866 on the same 48 cases. |

*Note.* On the 48 AR-AGD group means, the difference in RMSE (empirical minus trajectory) was −0.0043. The paired 95% interval from resampling eight experiments was −0.0102 to +0.0022.

##### *Sensitivity to fetal body weight adjustment in the flutamide study*

Assuming equal mean fetal weights across dose groups had little effect on the fitted AR-AGD model or its predictions. Excluding the two fetal pairs from Goto et al. (2004) also had little effect on prediction error when we refitted the power equation. When we repeated model selection, the proportional equation had a slightly lower Build cross-validation RMSE than the power equation (0.0689 versus 0.0707). It gave a larger error for the held-out groups and a substantially lower benchmark concentration for vinclozolin (Table S13). The benchmark estimate was particularly sensitive to the choice of equation. We retained the primary model.

**Table S13.** Effect of fetal body weight assumptions and equation selection on AR-AGD predictions and the vinclozolin benchmark concentration.

| Analysis | Build pairs | Equation | Eval RMSE | Skill | BMC10 (mg/L) |
| --- | --- | --- | --- | --- | --- |
| Primary analysis | 14 | Power | 0.0823 | 0.378 | 1.1997 |
| Equal fetal weights | 14 | Power | 0.0818 | 0.381 | 1.1587 |
| Fetal groups excluded, power refitted | 12 | Power | 0.0848 | 0.359 | 1.0081 |
| Fetal groups excluded, equation reselected | 12 | Proportional | 0.1013 | 0.234 | 0.2506 |

*Note.* All four analyses used the same 48 held-out AGD group means. Skill is the proportional reduction in RMSE relative to predicting no change from control. BMC10 is the nominal vinclozolin assay concentration corresponding to a 10% reduction in AGI.
